# Systematic CRISPRi profiling of the *Candida albicans* genome across metabolic environments

**DOI:** 10.64898/2026.12.24.776447

**Authors:** Meea Fogal, Anthony Hendriks, Lauren F. Wensing, Philippe C. Després, Nicholas C. Gervais, Rebecca S. Shapiro

**Affiliations:** Department of Molecular and Cellular Biology, University of Guelph, Guelph, Ontario, Canada

## Abstract

Despite the clinical importance of the human fungal pathogen *Candida albicans*, over half of its predicted genes remain functionally uncharacterized. Here, we establish genome-scale pooled CRISPR interference (CRISPRi) in *C. albicans*, enabling systematic interrogation of gene function across its diploid genome. From a portable plasmid library targeting 96% of annotated open reading frames, we generated approximately 11,000 distinct CRISPRi strains encompassing 83% of annotated genes through a single pooled transformation. Screening across diverse metabolic environments revealed over 1,000 genetic determinants of fitness, including 206 shared across all conditions and numerous previously uncharacterized genes. Analysis of sgRNAs across several conditions helped to identify two key sgRNA design features, targeting location and sequence, that influence sgRNA efficacy in *C. albicans*. Together, this work provides a scalable and transferable functional genomic resource for dissecting the genetic basis of fungal fitness across diverse environmental conditions and genetic backgrounds.

## Introduction

Fungal pathogens pose a significant threat to human health, causing approximately 6.5 million life-threatening infections annually and leading to approximately 2.5 million deaths worldwide.^1^ Cases of severe infection are expected to continue to rise as the population at risk increases, particularly among immunocompromised individuals.^2^ Among the most pervasive etiological agents of fungal infection is the human pathobiont *Candida albicans*.^3–5^ *Candida albicans* is intimately associated with its host as a commensal member of the microbiota in most healthy individuals.^6,7^ However, risk factors such as the use of broad-spectrum antibiotics, breaches in the gastrointestinal barrier, and impaired immune function can make the host susceptible to infections ranging in severity.^8^ The most severe infections, being invasive, have a grim mortality rate, upwards of 50%.^3,5^

Despite its importance in the microbiota and its potentially devastating health impacts, much is still unknown about this species’ biology. In fact, more than 50% of open reading frames (ORFs) in the *C. albicans* genome remain uncharacterized.^9^ Progress toward full genome characterization has been hindered in part by challenges in genetic manipulation. Indeed, its alternative codon usage, lack of a complete mating cycle, diploid genome, and inability to maintain circular autonomously replicating plasmids complicate classical molecular genetic techniques.^10^ Large-scale genetic mutant collections have substantially advanced our understanding of *C. albicans* biology.^11–15^ However, the ability to rapidly generate genome-scale libraries that enable interrogation of both essential and non-essential genes across diverse genetic backgrounds remains limited. Most *C. albicans* mutant libraries require a complex, multi-stage strain construction process, which has so far been limited to use in a single genetic background. Given the substantial genetic and phenotypic diversity among *C. albicans* isolates, the ability to readily exploit genome-scale libraries across diverse strain backgrounds is critical for understanding the full complexity of this species.

Recent developments in CRISPR-based technologies have provided the field with robust tools to probe gene function in *C. albicans*.^10,16–25^ Unlike traditional CRISPR systems, CRISPR interference (CRISPRi) employs a nuclease-deficient Cas9 (dCas9) fused to a transcriptional repressor and targeted to the promoter region of a gene of interest by a single guide RNA (sgRNA).^17,26^ This CRISPRi system effectively represses gene expression without generating double-stranded DNA breaks, enabling a programmable method to interrogate even essential gene function. Initial CRISPRi systems have been used to constitutively repress multiple genes in *C. albicans* and reveal associated phenotypes.^17^ CRISPRi is particularly amenable to large-scale functional genomics, as pooled sgRNA libraries enable the simultaneous construction of thousands of genetic perturbations, whose fitness effects can subsequently be quantified in parallel by sequencing the associated sgRNAs.^27^ CRISPRi functional genomic libraries have been developed in several organisms, including *Escherichia coli*, *Saccharomyces cerevisiae* and mammalian cells and have been used to quantitatively interrogate gene function across broad environmental and cellular conditions at a genome-wide scale.^28–30^ In *C. albicans*, the most recent CRISPRi platform introduced temporal control of gene repression and was expanded into a small, pooled library targeting 130 putative essential genes in multiple genetic backgrounds.^25^ This work provided proof-of-concept for the first condition-dependent fitness profiling via CRISPRi and established a framework for pooled CRISPRi screening in *C. albicans*. The foundational study has since been extended to complementary approaches, including pooled CRISPR activation (CRISPRa) screens for studying gene overexpression phenotypes.^31^

Here, we establish genome-scale pooled CRISPRi in *C. albicans*, generating a library targeting ∼83% of annotated ORFs through a large-scale pooled transformation, underscoring the efficiency and scalability of this approach. By screening this library across distinct nutritional environments, we identify a core set of genetic determinants of fitness and uncover environment-dependent genetic vulnerabilities. We further leverage these large-scale screening data to establish empirical sgRNA design principles for effective transcriptional repression in *C. albicans*. Together, this work establishes the largest functional genomic resource in *C. albicans* to date, providing a scalable and versatile platform for systematic interrogation of gene function across diverse genetic backgrounds and environmental conditions.

## Results

### Efficient construction of a genome-scale pooled CRISPRi library in Candida albicans

A key consideration in developing a genome-scale CRISPRi library is maximizing the number of genes that can be effectively repressed while minimizing the number of sgRNAs required per gene. Thus, we first sought to determine an optimal targeting region for sgRNA library design. In our previous CRISPRi studies in *C. albicans,* we had limited access to transcriptional start site (TSS) annotations, and thus we approximated sgRNA targeting to be ∼50-150 bp upstream of the start codon. Recently, however, the TSS has been mapped for most genes in the *C. albicans* genome.^32^ As CRISPRi-mediated repression in other eukaryotes is most effective near the TSS, we compared repression achieved by sgRNAs targeting the TSS versus the start codon. We selected *KSP1* and *CRZ1*, two genes with significant weighted 5’ UTR lengths (-801 and -688, respectively), as test cases. For each gene, 6-7 sgRNAs targeting either the TSS or the start codon were cloned into our constitutive CRISPRi plasmid and transformed into *C. albicans*, generating independent repression strains, and quantified gene expression via RT-qPCR. For both genes, sgRNAs targeting the TSS achieved maximal repression (**Figures 1A and 1B**). Although sgRNAs with the strongest repression clustered between -300 bp to +50 bp relative to the TSS, we did not see a trend between repression efficiency and distance from the TSS. Modest repression was also observed upstream of the *KSP1* start codon, whereas no repression was observed for *CRZ1* in this region. These results suggest that targeting near the TSS enhances CRISPRi repression efficiency in *C. albicans*, although targeting the start codon can still achieve modest repression, and they informed our design of sgRNAs for the *C. albicans* genome-wide library.

**Figure 1.**
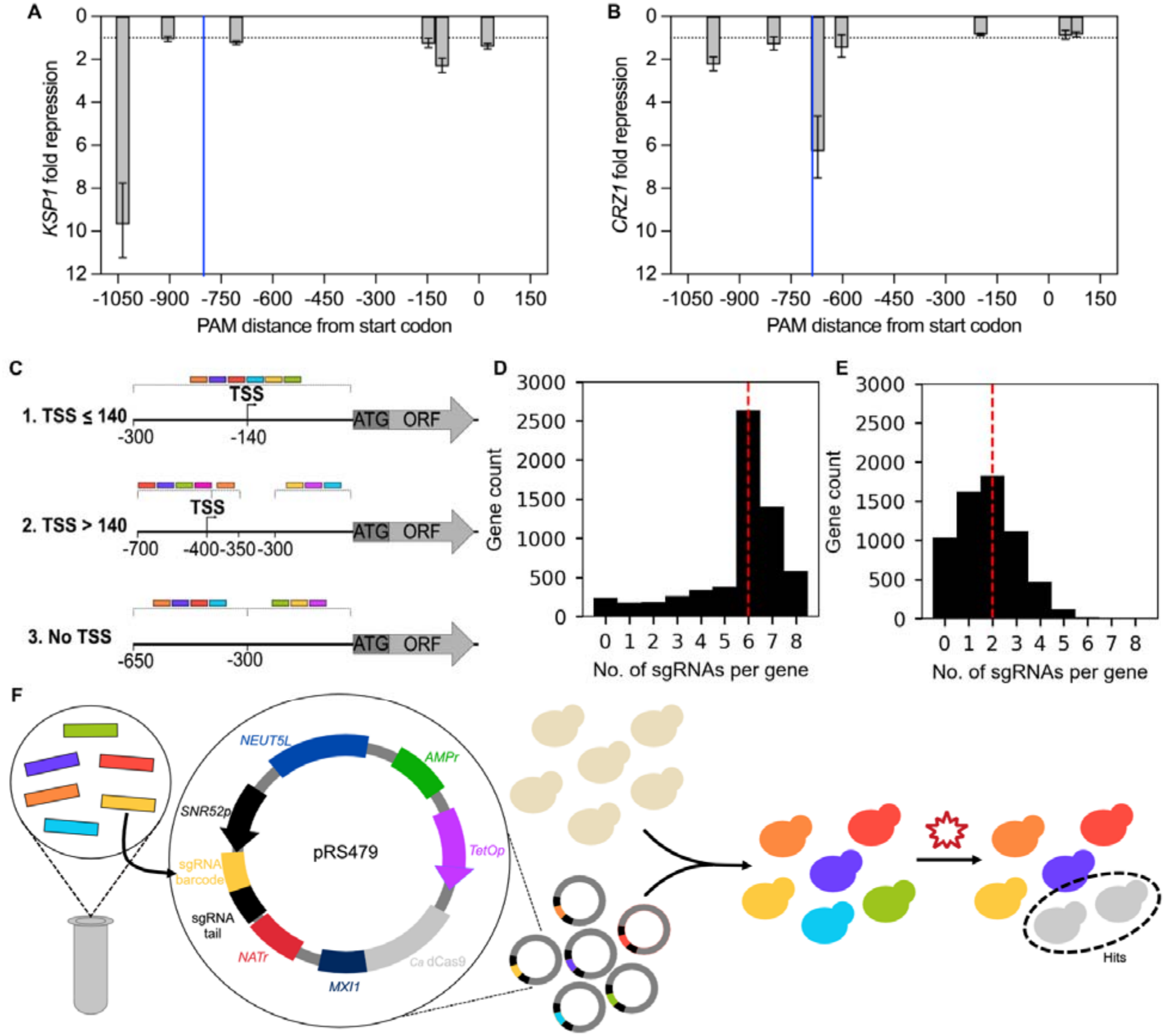
Design and generation of a genome-wide CRISPRi library in *C. albicans.* **(A-B)** Comparing sgRNA target location and CRISPRi efficacy. CRISPRi strains were created using 6-7 unique sgRNA molecules at varying positions in the promoter region upstream either the start codon or predicted TSS (denoted by a blue line) and fold repression of *KSP1* (A) or *CRZ1* (B) was monitored by RT-qPCR. Barplots represent the mean fold-repression and standard deviation of each CRISPRi strain compared to a non-targeting CRISPRi control. The mean fold-repression of the control is denoted by the dotted line. **(C)** sgRNA library design rationale. sgRNAs were designed based on three scenarios: I. For genes with a predicted TSS within 140 bp of the start codon, the top six ranking sgRNA sequences were selected within 300 bp from the start codon. II. For genes with a predicted TSS>140 bp from the start codon, we selected the top five ranking sgRNAs between -300 to +50 bp relative to the TSS and the top three ranking sgRNAs between 0 and -300 bp from the start codon. III. For genes with no predicted TSS, we selected the top four ranking sgRNAs between 0 and -300 bp of the start codon and the top three ranking sgRNAs between -300 and -600 bp of the start codon. **(D)** Histogram depicting the number of sgRNAs per gene in the designed sgRNA library. The median is denoted by the red dashed line. **(E)** Histogram depicting the number of sgRNAs per gene captured in the *C. albicans* fungal library. The median is denoted by the red dashed line. **(F)** Simplified schematic of the generation and screening of a pooled *C. albicans* functional genomic library. A median of 6 sgRNAs per gene were cloned into the regulatable CRISPRi plasmid vector from a pooled oligonucleotide sgRNA library. The plasmid library was transformed in bulk into *C. albicans*. The resultant fungal library can be grown in a condition of interest with changes in strain abundance tracked by high-throughput sequencing. Depletion of a strain indicates a fitness defect conferred by its sgRNA and, by extension, its target gene.

Guided by our initial assessment of sgRNA positional effects, we designed a genome-scale CRISPRi library targeting both TSS- and start codon-proximal regions. This strategy maximized promoter coverage while accommodating variation in TSS location and availability of suitable sgRNA target sites, with the potential to capture a range of transcriptional repression strengths. Using the eukaryotic CRISPR guide RNA design tool (EuPaGDT)^33^ to identify and predict efficiency, we selected sgRNA targeting regions proximal to the TSS and/or start codon based on the availability of TSS annotations and predicted 5’UTR length (**Figure 1C**; see methods). Altogether, we designed 35,168 sgRNAs, with between 1-8 sgRNAs per ORF (**Figure 1D, Table S1**). We targeted 5953/6193 (96%) ORFs with at least 1 sgRNA, with a median coverage of 6 sgRNAs per targeted gene. We additionally incorporated 350 non-targeting sgRNAs as negative controls. We synthesized the sgRNA library as a pool of single-stranded DNA oligonucleotides and collectively cloned it into our previously established regulatable CRISPRi vector, in which dCas9 expression — and thus target gene repression — is controlled by the presence or absence of anhydrotetracycline (ATc).^25^ Through pooled transformation into the *NEUT5L* safe-harbour locus of *C. albicans* SC5314,^34^ we generated a fungal library in which each sgRNA serves both as a programmable mediator of gene repression and as a molecular barcode for quantifying strain abundance.

We used sequencing to validate sgRNA representation in the pooled libraries. In the plasmid library, ∼99.9% of designed sgRNAs were detected, with the distribution of sgRNAs/ORF comparable to that of the designed oligonucleotide sgRNA library (**Figure S1 A,B**). In the fungal pool, ∼32% of designed sgRNAs were reliably represented (**Figures 1E, S1C,D**). Despite this reduction in sgRNA representation, the final fungal library encompassed approximately 11,000 distinct CRISPRi strains targeting 83% of annotated ORFs, with a median of two sgRNAs per gene (**Table S1**). Generating a collection of this scale through large-scale pooled transformation demonstrates the efficiency and scalability of CRISPRi-based functional genomic library construction in *C. albicans* (**Figure 1F**).

Importantly, the pooled CRISPRi plasmid library, which encompasses 96% of annotated *C. albicans* ORFs, will be made available to the research community through Addgene. The availability of the library as a plasmid pool significantly expands its utility, enabling researchers to generate their own genome-scale CRISPRi collections without the need to independently design, synthesize or clone thousands of sgRNAs. Moreover, building on our previous demonstration of pooled CRISPRi screening across distinct *C. albicans* genetic backgrounds,^25^ this resource provides a framework for comparative functional genomic analyses in diverse clinical and laboratory isolates. As such, the library represents not only a functional genomic resource for SC5314 but also a transferable platform for investigating the genetic basis of phenotypic diversity across the species.

### Genome-scale CRISPRi screening reproducibly identifies genetic determinants of fitness

Having successfully generated this genome-scale CRISPRi library for *C. albicans*, we first sought to benchmark it under standard laboratory growth conditions to assess its ability to reproducibly identify genes required for *C. albicans* fitness. In two independent experiments, each consisting of three biological replicates, we grew the library in rich medium (YPD) at 37°C, with and without ATc. Cultures were passaged three times for a total of 18 generations. We quantified relative CRISPRi strain abundance by sequencing the sgRNA barcodes and compared the initial inoculum to samples after 18 generations using previously established analysis pipelines.^25,31^ In the CRISPRi-OFF condition (growth with ATc), the relative abundance of sgRNAs targeting ORF promoters and random sgRNAs remained mostly unchanged and centered around a log_2_ fold-change (log_2_FC) of zero (**Figure S2A**). This suggests minimal impact on gene regulation when the CRISPRi system is inactive, as expected. In contrast, the relative abundance of sgRNAs targeting ORF promoters in the CRISPRi-ON (growth without ATc) condition decreased dramatically compared to random sgRNAs (**Figure 2A**). We used the distribution of random sgRNAs in the CRISPRi-ON condition to define a log_2_FC threshold for depletion (false discovery rate <0.05) and identify genes with significantly depleted relative abundance, which we refer to as hits. We identified 397 hit sgRNAs in the first experimental replicate and 631 in the second, with 252 shared sgRNA hits between both (**Tables S2** and **S3**). Biological replicates within each experiment were highly correlated (**Figure S2B**). Furthermore, despite discrepancies in the magnitude of hits recovered in each replicate, the log_2_FC of sgRNAs between the experimental replicates were well correlated (Pearson Correlation coefficient r=0.94) (**Figure 2B**). The most strongly depleted sgRNAs were consistently identified as hits in both experimental replicates. Replicate-unique hits were almost entirely confined to replicate 2 (338 of 339), reflecting its more permissive hit threshold (**Figure 2C**). A further 144 replicate 1 hits and 41 replicate 2 hits could not be compared, as their corresponding sgRNAs did not pass the detection threshold in the starting inoculum of the other replicate. Together, these results demonstrate that fitness defects conferred by individual sgRNAs are reproducible across independent genome-scale CRISPRi screens under standard growth conditions.

**Figure 2.**
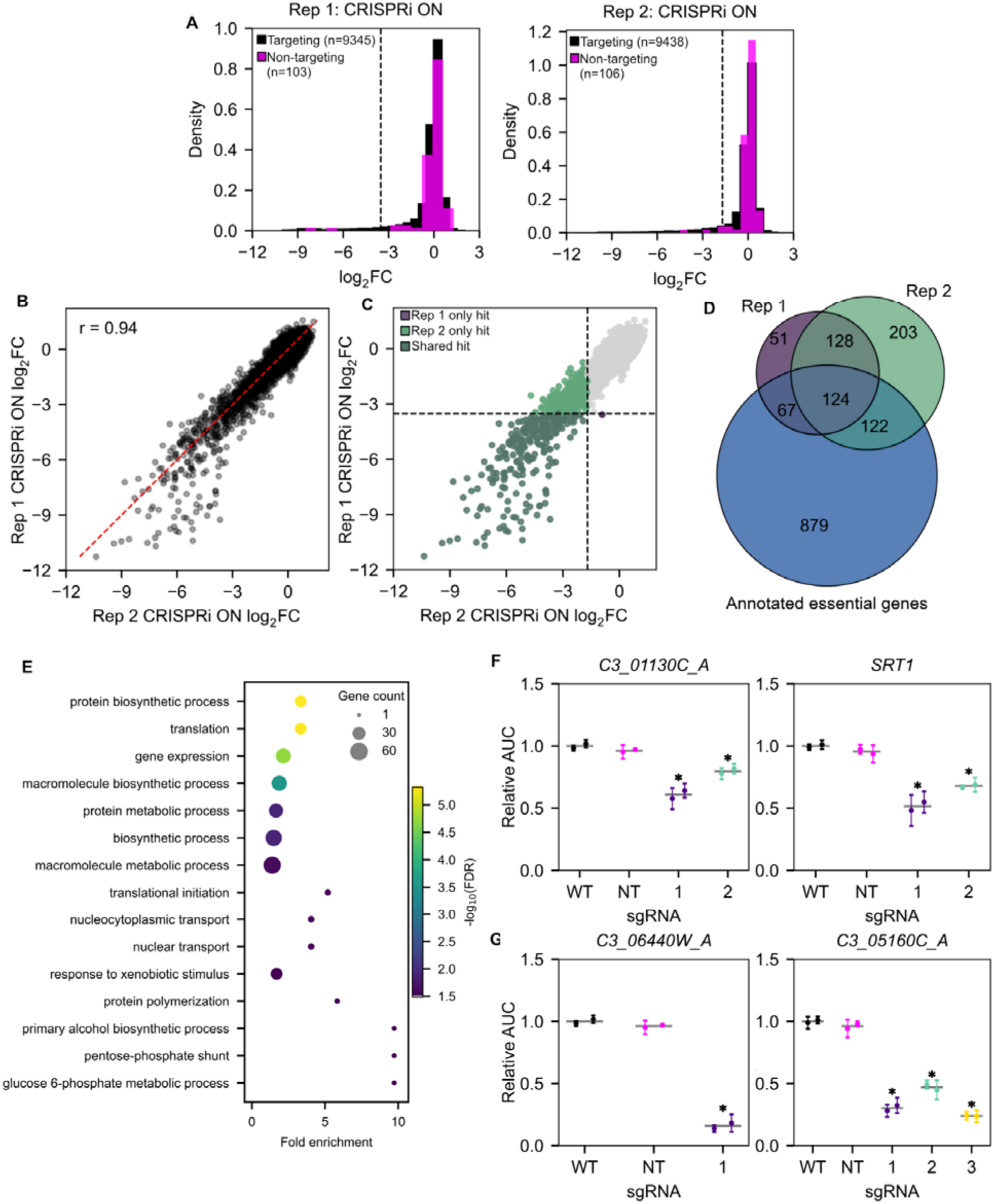
Pooled genome-wide CRISPRi screening reproducibly identifies genes required for fitness in rich medium. **(A)** Distributions of sgRNA log_2_FCs with CRISPRi on, from the initial inoculum to the final timepoint after 18 generations of growth for experimental replicates 1 and 2. The significance threshold based on FDR<0.05 is denoted by the dashed line. **(B)** Correlation of all sgRNA log_2_FCs between experimental replicates with CRISPRi repression (CRISPRi ON). The red dashed line denotes a hypothetical 1:1 relationship. Pearson Correlation coefficient r=0.94 is reported. **(C)** Scatterplot of all sgRNA log2FCs in experimental replicates 1 and 2 with CRISPRi repression (CRISPRi ON). Dashed lines indicate significance threshold (FDR<0.05) for the corresponding replicate. Each data point represents a single sgRNA, coloured to represent the experimental replicate where it was deemed a hit. sgRNAs without a log2FC value in both replicates are not plotted, including 144 hits in replicate 1 only and 41 hits in replicate 2 only. **(D)** Venn diagram showing the intersection of hits identified in experimental replicates 1 and 2 and *C. albicans* genes annotated as putatively essential by transposon mutagenesis.^11^ The putative essential gene dataset was restricted to the 1,192 genes for which at least one sgRNA was reliably detected in the starting inoculum of at least one experimental replicate. **(E)** Dot plot of the top 15 enriched biological process GO terms for the 252 gene hits shared between experimental replicates 1 and 2 ranked by FDR and represented by a minimum of 3 genes. Dot position indicates fold enrichment, dot size indicates the number of hit genes annotated to each term and colour indicates FDR. **(F-G)** Relative AUC from growth curve assays of CRISPRi strains expressing a non-targeting control sgRNA (NT) or each hit sgRNA targeting *C3_01130C_A* and *SRT1*, which were significantly depleted in the CRISPRi screens but not previously annotated as essential (F), or *C3_06440W_A* and *C3_05160C_A*, which were significantly depleted in the CRISPRi screens and previously annotated as essential (G). AUC for each strain is normalized to WT (SC5314). Grey bars indicate the mean of two biological replicates and error bars show 95% confidence interval of 3 technical replicates. Asterisks mark sgRNAs that differ significantly from WT (two-sided Welch’s T-test vs WT, P<0.05).

Having established the reproducibility of the genome-scale screens, we next examined the genes consistently required for fitness under nutrient-rich growth conditions. We identified 252 genes that were reproducibly depleted (**Figure 2D**). For 245 of these genes, the same sgRNA was identified as a hit in both screen experimental replicates and seven genes were recovered by two sgRNAs each. The remaining seven genes were identified as hits via distinct sgRNAs in each experimental replicate. Thus, gene-level fitness defects shared between experimental replicates were in most cases supported by the same sgRNA, indicating that reproducibility extends to individual sgRNAs as well as genes.

Consistent with their effects on fitness, these 252 shared gene hits were enriched for fundamental biological processes, including translation, gene expression, and metabolism, via Gene Ontology (GO) analysis (**Figure 2E**, **Table S4**). To further benchmark the performance of our CRISPRi screens, we compared gene hits identified in each experimental replicate against a list of 1,610 genes previously identified as essential for growth under standard laboratory conditions in a transposon mutagenesis screen of a haploid derivative of *C. albicans*.^11^ To ensure datasets were comparable, we restricted analysis to genes for which at least one sgRNA was reliably detected in the starting inoculum of at least one experimental replicate of our CRISPRi screens, retaining 1,192 annotated essential genes for comparison. We show that 313 of 695 (∼45%) total gene hits identified across both experimental replicates of our CRISPRi screen were also previously classified as putatively essential (**Figure 2D**). The partial overlap between datasets likely reflects differences in both the genetic perturbation strategies, *C. albicans* strain backgrounds used and screening temperature. Together, these analyses demonstrate that genome-scale CRISPRi reproducibly identifies biologically coherent fitness determinants while recovering a substantial subset of previously defined essential genes in *C. albicans*.

To validate that the significant depletion in our screens resulted from reduced fitness, we constructed individual CRISPRi strains for nine gene hits identified in our screens. Genes were selected based on strength of depletion (Log_2_FC), support by multiple sgRNAs, and fall into two categories: significantly depleted uniquely in our screens (*C1_06590C_A*, *SRT1*, *C3_01130C_A*, *C2_08520C_A*, *C1_06530C_A*) and significantly depleted in our screen while also previously annotated as essential^11^ (*C3_06440W_A*, *C3_05160C_A*, *CR_00490W_A*, *MDN1*). These gene candidates were supported by 17 screen-positive sgRNAs tested in follow-up growth assays. For five of the nine genes, we also tested a single sgRNA that did not meet the criteria for a screen hit. Individual phenotypic validation revealed a high degree of concordance with our pooled screening results: 88% (15/17) of screen-positive sgRNAs conferred significant growth defects, whereas none of the five screen-negative sgRNAs did (**Figure S2C**). Two gene candidates from each category, *C3_01130C_A* and *SRT1* (**Figure 2F)** as well as *C3_06440W_A* and *C3_05160C_A* (**Figure 2G**) exhibited particularly strong and reproducible growth defects, providing examples of both categories of genes with significant growth defects identified by our screens and validating the efficacy of our CRISPRi screening platform.

### Genome-scale CRISPRi reveals condition-specific genetic requirements across metabolic environments

Having established the performance of the genome-scale CRISPRi library under standard growth conditions, we next asked whether it could resolve changes in genetic requirements across distinct metabolic environments. *C. albicans*’ ability to exploit diverse nutrient sources contributes to its adaptation to distinct host environments. We thus sought to determine how genetic requirements for fitness shift in response to both nutrient availability and carbon source, using a combination of complex and chemically defined growth media. We therefore screened the library in three additional nutritional environments: a nutrient-rich medium containing sucrose (YPS), a synthetic defined medium containing dextrose (SD+dextrose), and a synthetic defined medium containing GlcNAc (SD+GlcNAc). As above, we quantified strain abundance by sequencing sgRNA barcodes and compared their relative abundance between the initial inoculum and samples collected after 18 generations. Biological replicates within the YPS and SD+GlcNAc conditions were well correlated, with more modest correlation in SD+dextrose (**Figure S3A**).

Using the same analysis pipeline applied to the YPD screens, we identified 796 genes significantly depleted in YPS, 642 in SD+GlcNAc, and 440 in SD+dextrose, each represented by at least one sgRNA (**Tables S3** and **S5**). For subsequent comparisons, we combined gene hits from the two independent YPD experimental replicate screens, yielding 695 genes significantly depleted under standard nutrient-rich conditions. The non-targeting sgRNA distributions were comparable in YPS, SD+GlcNac, SD+dextrose (σ=0.36-0.39) but broader in the two YPD experimental replicates (σ=1.18 and 0.63; **Figure S3B**). The magnitude of hits should therefore not be compared directly across all screens.

To identify shared and distinct genetic contributions to fitness across metabolic environments, we compared gene-level hits across all four conditions (**Figure 3A**). We identified 206 genes that were consistently recovered across all four screens, representing a core set of fitness determinants shared across the environments tested. We additionally identified 147, 60, 166, and 50 genes recovered exclusively in YPS, YPD, SD+GlcNAc, and SD+dextrose, respectively (**Figure 3A**). Interestingly, 88 genes were recovered exclusively in the two minimal-media conditions, whereas 267 genes were recovered exclusively in the two nutrient-rich conditions. Together, these distinct patterns of depletion suggest that metabolic context shapes the genetic requirements for growth in *C. albicans*.

**Figure 3.**
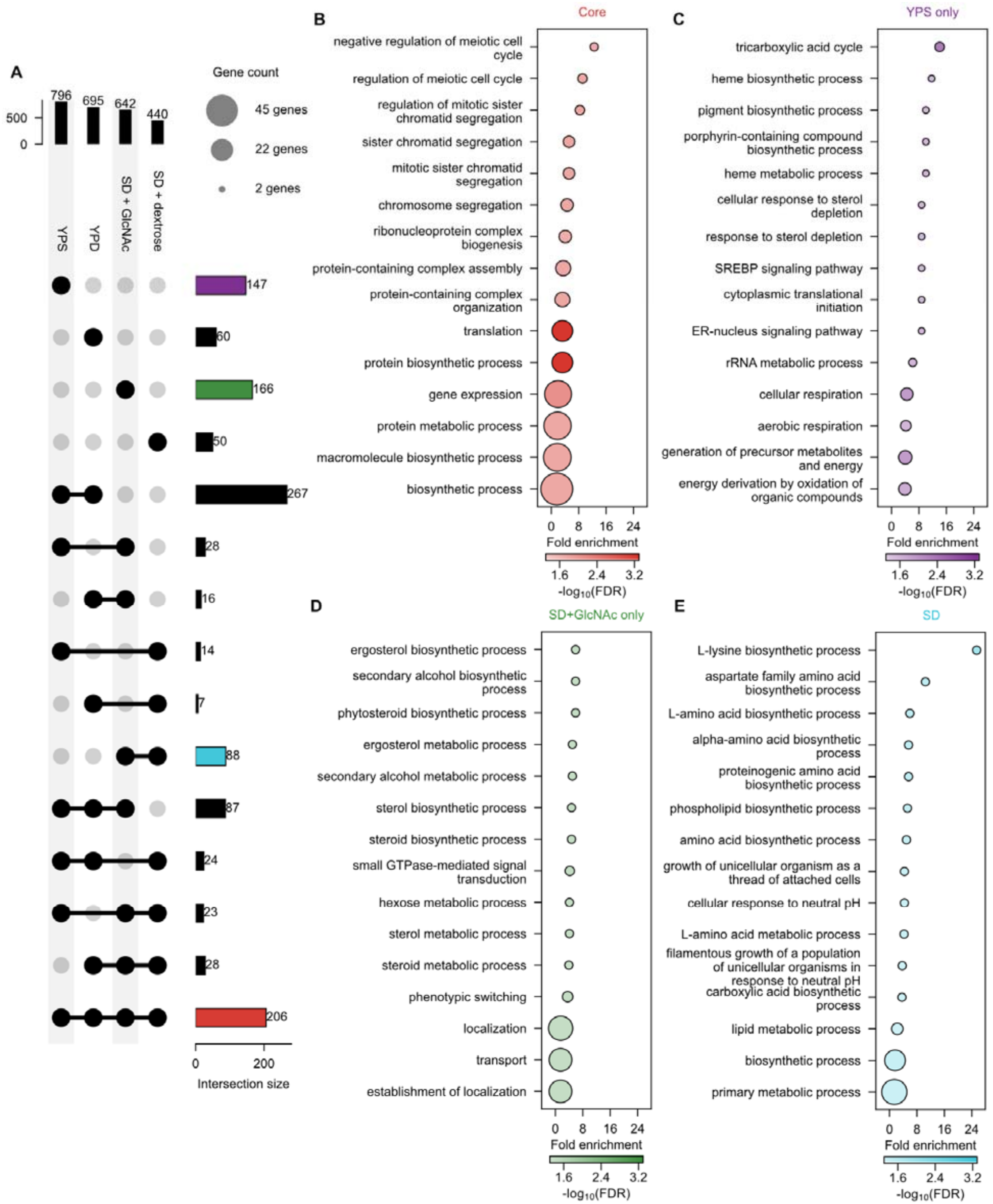
Pooled genome-scale CRISPRi screening across diverse metabolic environments reveals both shared and condition-specific fitness determinants in *C. albicans.* (A) UpSet plot showing the intersections of gene hits recovered from screening across four distinct metabolic environments: YPS, YPD, SD+GlcNAc and SD+dextrose. Set sizes indicate the total number of hits identified in each condition. Intersection sizes indicate the number of gene hits shared by the combination of conditions marked beside each bar. Selected intersections are coloured to match the GO analyses in (B)-(E). **(B-E)** Dot plot of the top 15 enriched biological process GO terms, ranked by FDR and represented by a minimum of 3 genes, for (B) the 206 core hits shared across all four conditions, (C) 147 YPS-specific hits, (D) 166 SD+GlcNAc-specific hits and (E) 88 SD+dextrose-specific hits. Dot position indicates fold enrichment; dot size indicates the number of hit genes annotated to each term and colour indicates FDR.

To characterize the biological processes associated with each of these gene sets, we performed GO enrichment analysis on the core and condition-specific hit categories (**Tables S6-S9**). The top 15 enriched GO terms for the core 206 genes revealed several biological processes important for cell growth and division, including regulation of mitotic sister chromatid segregation, ribonucleoprotein complex biogenesis, and translation (**Figure 3B**), consistent with these genes supporting fundamental cellular functions required across metabolic environments. Genes uniquely required for growth on YPS were enriched for several GO terms related to cellular respiration and sterol depletion/signaling (**Figure 3C**), suggesting a role for mitochondrial metabolism and membrane homeostasis during sucrose metabolism. SD+GlcNAc hits were enriched for biological processes related to membrane sterol homeostasis and regulation of cell wall biogenesis (**Figure 3D**). This is consistent with the established role of GlcNAc as an inducer of hyphal morphogenesis and cell wall remodelling in *C. albicans*. Hits shared across minimal media (SD+GlcNac and SD+dextrose) were enriched for amino acid biosynthesis and the biosynthesis of other biomolecules, such as lipids and carboxylic acids (**Figure 3E**). This reflects the increased biosynthetic demand associated with growth in chemically defined, nutrient-limited media compared to nutrient-rich conditions. The coherent GO terms representing each of these gene sets show that metabolic context can reshape the cellular processes underlying *C. albicans* fitness while maintaining a conserved core of fundamental growth functions.

### Gene-level analysis reveals core and condition-specific fitness determinants

To identify individual genes with compelling fitness phenotypes within the groups defined in Figure 3, we examined gene-level z-scores across metabolic environments (**Figure 4**). We derived gene-level z-scores from the median of the sgRNA z-scores for each gene, where each sgRNA’s log_2_FC was expressed relative to the distribution of non-targeting sgRNAs in the same screen. Among the core fitness determinants, we recovered several well-characterized essential genes, including *ARO1*, *MET6*, *CLB2*, and *PMT2*. Importantly, our screens also revealed fitness contributions from several uncharacterized genes. Repression of *C1_06590C_A*, which has not previously been classified as essential, resulted in significant depletion across all four environments, supported by two independent sgRNAs. Orthologs of this gene have predicted roles in RNA polymerase II complex binding and chromatin binding.^9^ We also identified two uncharacterized genes, *C3_05160C_A* and *C3_02840W_A*, whose fitness phenotypes were supported by multiple independent sgRNAs across all four conditions. Both genes were previously classified as essential through transposon mutagenesis.¹¹ Although neither has been functionally characterized in *C. albicans*, orthologs of *C3_05160C_A* are implicated in pre-60S ribosomal subunit assembly and 5.8S rRNA maturation, whereas orthologs of *C3_02840W_A* are implicated in RNA binding and RNase MRP/RNase P activity.^9^

**Figure 4.**
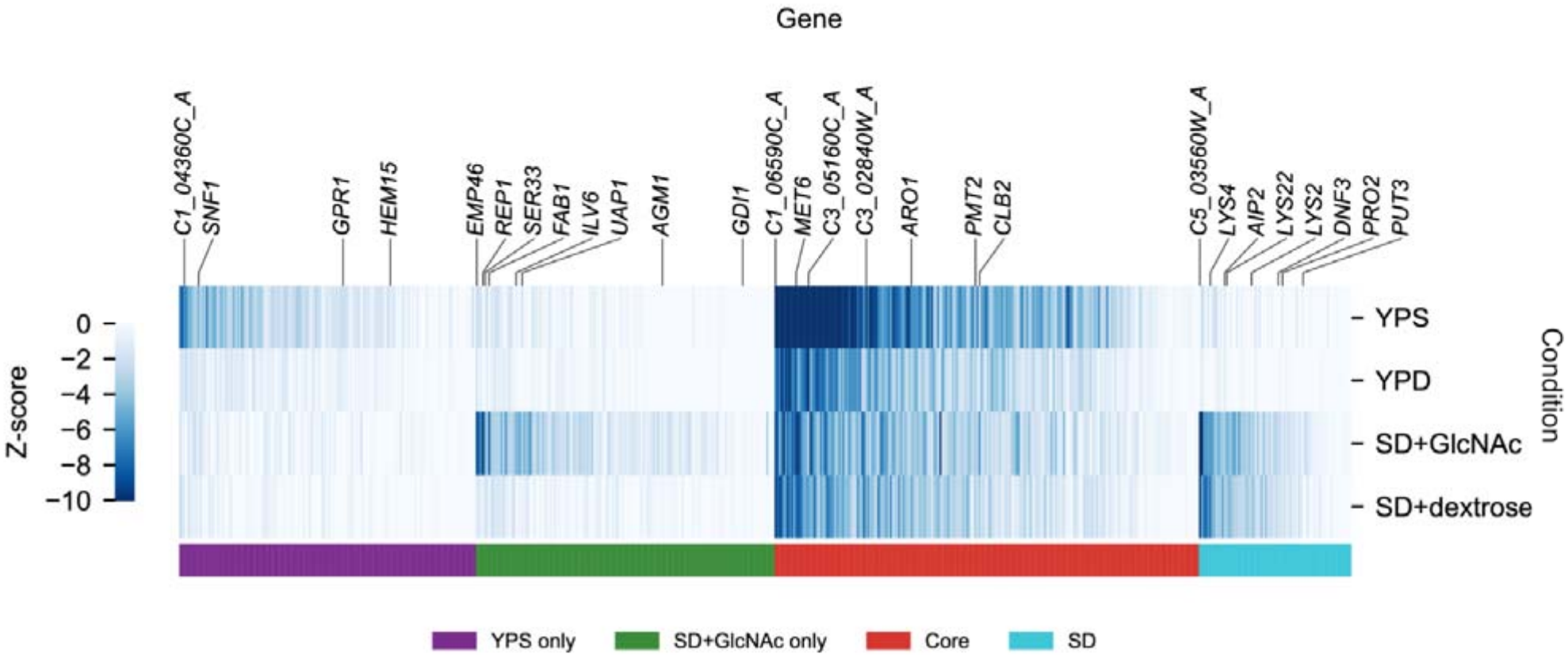
Shared and condition-specific fitness determinants across metabolic environments include known and uncharacterized genes. Heatmap of gene-level z-scores in each of the four metabolic conditions. The magnitude of the fitness defect (z-score) is depicted by a colour gradient. Genes are grouped and colour-coded based on the conditions in which they are hits. Genes that were hits in other condition combinations are not shown. Labelled genes are examples from each group and include both characterized and uncharacterized genes.

Among genes recovered exclusively in YPS, we identified established regulators of carbon sensing and metabolism, including *GPR1*, which encodes a G-protein-coupled receptor implicated in sugar-responsive signalling in S. cerevisiae, and *SNF1*, which encodes a conserved protein kinase central to carbon metabolism.^9,35^ The fitness phenotype associated with *SNF1* was supported by two independent sgRNAs. Beyond these established metabolic regulators, our screens implicated additional cellular processes in fitness during growth in YPS. One such example was heme biosynthesis, represented by *HEM15*, consistent with the enrichment of heme and tetrapyrrole biosynthetic processes GO terms (**Figure 3C**). Notably, the uncharacterized gene *C1_04360C_A*, predicted to encode a protein with ATPase inhibitor activity, also exhibited a pronounced fitness defect during growth in YPS.^9^

Screening in SD+GlcNAc recovered genes with established roles in GlcNAc utilization and signalling, including *UAP1* and *AMG1*, as well as GlcNAc-responsive genes, including *REP1* and *GDI1*. Intriguingly, growth in GlcNAc also appeared to impose distinct biosynthetic requirements. Repression of *SER33*, a predicted enzyme involved in amino acid biosynthesis, and *ILV6*, a putative regulatory subunit of acetolacetate synthase, resulted in significant depletion supported by two independent sgRNAs for each gene.^9^ The phenotype associated with *SER33* was particularly striking given that both minimal-media conditions were similarly limited in amino acids. Additional fitness determinants included *FAB1*, one of the most strongly depleted genes in this condition, and *EMP46*, whose *S. cerevisiae* ortholog functions in ER-to-Golgi vesicular trafficking.^9^

Genes shared between the SD+GlcNAc and SD+dextrose conditions were enriched for functions expected to support growth in amino acid-limited minimal media. These included genes involved in amino acid biosynthesis (*LYS2*, *LYS22*, *PRO2*), regulation of amino acid utilization (*PUT3*), and responses to amino acid starvation (*LYS4*, *AIP2*). We also identified two strongly depleted genes in this category, *C5_03560W_A* and *DNF3*, with no previously characterized role in supporting growth under these conditions. Overall, these results demonstrate that gene-level fitness requirements vary substantially across metabolic environments, with distinct conditions imposing biologically coherent genetic dependencies. Our screens recovered genes with established roles consistent with each growth condition and identified previously uncharacterized genes with potential roles in condition-specific fitness.

### Defining sgRNA design principles for CRISPRi in Candida albicans

The performance of pooled CRISPRi screens is largely dependent on sgRNA efficacy, yet design rules for predicting efficient sgRNAs have been largely derived from and validated in mammalian systems. Whether these same design principles extend to fungal pathogens such as *C. albicans* remains unclear. To answer this question, we leveraged our CRISPRi functional genomic data to examine how sgRNA characteristics, such as target location and sequence, influence guide efficiency. We focused on all designed sgRNAs targeting genes identified as hits in at least one of the four growth conditions (1,211 genes and 2,914 sgRNAs). Each sgRNA was assigned a single classification across all four screens: a hit if it was significantly depleted in at least one screen and a non-hit otherwise. By restricting our analysis to genes associated with measurable fitness defects, we sought to identify sgRNA characteristics associated with successful phenotypic detection in pooled CRISPRi screens. For each sgRNA characteristic, we calculated and compared the proportion of hits among sgRNAs with that characteristic, which refer to as the hit fraction. The scope of this analysis is limited to the available sgRNA sequence and positional diversity in our designed sgRNA library, as sgRNAs were prioritized by a compositional score predicting sgRNA efficacy based largely on sequence via an algorithm developed for eukaryotic CRISPR guide design.^33^ Additionally, sgRNAs were selected based on defined windows relative to the TSS and start codon based on preliminary experiments.

First, we asked whether sgRNAs designed relative to the transcriptional start site (TSS) or the start codon differed in efficacy. Among genes with a predicted 5′ UTR >140 bp, we observed no significant difference in the hit fraction of sgRNAs designed relative to the TSS and those designed relative to the start codon (45% vs 39%, p=0.13; **Figure 5A**). Instead, sgRNA activity depended more on the distance of the target site to the reference point (TSS or start codon). When we grouped sgRNAs into 50-bp positional bins, the hit fraction varied significantly across positions (**Figure 5B**). sgRNAs located -150 to -50 bp upstream of the reference point had a higher hit fraction (58 to 61%), significantly more than sgRNAs in the most distal upstream bins (-300 to -150 bp; 39 to 47%) or sgRNAs located at or immediately downstream of the reference point (0 to 50 bp; 34%). Additionally, there was no significant difference in the hit fraction for sgRNAs targeting the same or opposite strand of the coding sequence (49% vs 50%; **Figure 5C**). These findings highlight target position as an important predictor of sgRNA performance and suggest that both TSS- and start codon-proximal regions can be effectively targeted for CRISPRi in *C. albicans*.

**Figure 5.**
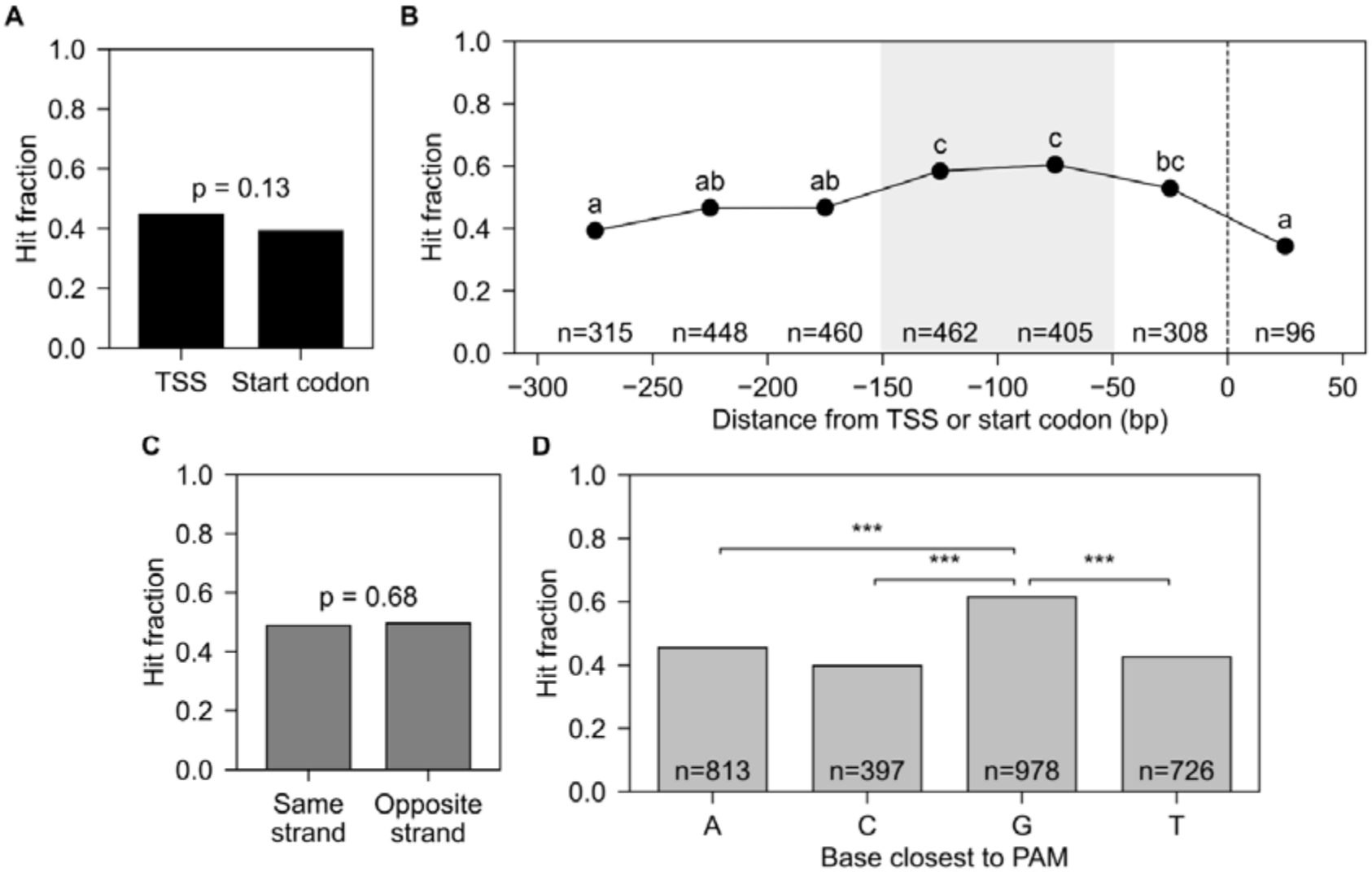
Empirically derived sgRNA principles for CRISPRi in *C. albicans.* **(A)** Hit fraction of sgRNAs designed relative to the TSS (n=440) or the start codon (n=304). Includes all sgRNAs (hits and non-hits) of genes with long 5’ UTRs (>140 bp) and at least one hit sgRNA in any screen. Each sgRNA is counted only once as a hit if depleted in at least one screen. sgRNAs in both design windows (n=186) were excluded. The difference in hit fraction between groups was tested using Fisher’s exact test. **(B)** Hit fraction of sgRNAs according to their distance from design reference point (TSS or start codon). All sgRNAs of genes with at least one hit sgRNA in any screen were grouped into 50 bp bins, with each sgRNA counted once. sgRNAs targeting genes without an annotated TSS are excluded (n=420). The dotted line denotes the reference point (position 0). The number of unique sgRNAs per bin, n, are displayed below each point. The 0 to 50 bp bin contains only sgRNAs from genes with long 5’UTRs. Bins sharing a letter are not significantly different (Fischer’s exact test, Bonferroni corrected, all p<0.05). **(C)** Hit fraction of sgRNAs targeting the same (n=1185) or opposite (n=1729) strand as the coding sequence. Includes all sgRNAs of genes with at least one hit sgRNA in any screen. The difference in hit fraction between groups was tested using Fisher’s exact test. **(D)** Hit fraction of sgRNAs based on identity of base closest to PAM. Includes all sgRNAs of genes with at least one hit sgRNA in any screen. The number of unique sgRNAs ending in each base, n, are displayed. Brackets indicate significant pairwise differences (Fischer’s exact test; Bonferroni corrected,***p<0.001) and comparisons without a bracket are not significant.

We next asked whether intrinsic sequence features were also associated with sgRNA performance. We examined whether the identity of the PAM-proximal nucleotide was associated with sgRNA efficacy and found that sgRNAs ending in G had the highest hit fraction (62%), differing significantly from A, C or T (40 to 46%), which did not differ from one another (**Figure 5D**). Despite incorporating several compositional sgRNA properties, the sgRNA ‘total score’, EuPaGDTs composite efficiency metric, was nearly identical for guides that were hits in at least one screen and those that never were (**Figure S4**), indicating a negligible effect on CRISPRi efficacy in our screens. Together, these empirically derived design rules can inform more effective sgRNA selection and improve the efficiency and reliability of future CRISPRi studies in *C. albicans*.

## Discussion

The ability to systematically perturb gene function at a genome scale has transformed our understanding of cellular biology, yet such approaches remain challenging in many microbial pathogens. Here, we establish genome-scale pooled CRISPRi in *C. albicans*, generating a collection targeting 83% of annotated ORFs through a single pooled transformation. Screening this library across diverse metabolic environments revealed both broadly shared and environment-dependent genetic contributions to fitness, including those of numerous previously uncharacterized genes. Furthermore, the scale of our screening data enabled us to empirically derive principles for sgRNA design in *C. albicans*, providing insights that can inform future applications of CRISPRi. Beyond the biological insights gained from these screens, this work establishes an efficient, scalable and transferable framework for functional genomic interrogation of a major human fungal pathogen.

Regulatable CRISPRi complements existing genetic resources in *C. albicans* by enabling systematic interrogation of gene dosage across both essential and non-essential genes within a single screening platform.^11,13–15,36,37^ Regulatable CRISPRi complements existing genetic resources by enabling systematic interrogation of gene dosage across both essential and non-essential genes within a single screening platform.^11,13,15^ The CRISPRi system used in this work enables regulatable repression of any ORF and allows essential genes to be both identified under a given selective pressure and phenotypically characterized. More recent libraries have incorporated repression strategies to access essential genes^14,37^ but remain restricted to a single genetic background. This restriction typically reflects genetic manipulation constraints and is consequential given that *C. albicans* isolates are highly diverse in genome structure, virulence, drug susceptibility and stress tolerance.^38–42^ While we demonstrate results in the well-characterized reference strain *C. albicans* SC5314 here, the pooled plasmid library, representing 96% of ORFs in the genome, is portable to other genetic backgrounds for comparative functional genomics.^25^

Hits from each condition were largely interpretable against known biology, although how specifically they could be attributed to the metabolic environment depended on the medium. In the minimal SD-based conditions, where the supplied carbon source was the only one available, hits were attributable to that selective pressure, For example, GlcNAc is a potent inducer of filamentation^43^, a process that is dependent on ergosterol biosynthesis.^44,45^ Thus, enrichment of sterol-related GO biological processes in SD+GlcNAc hits was expected. In contrast, YPS is nutrient-rich, offering alternative energy sources such as peptides and amino acids alongside the non-preferred carbon source sucrose. TCA cycle-related hits in this condition were difficult to attribute to sucrose specifically for two related reasons. First, the TCA cycle is central to catabolism of many macromolecules, and as a Crabtree-negative species, *C. albicans* relies heavily on respiration and thus the TCA cycle for energy when oxygen is available.^46,47^ Defects in this pathway could therefore potentially impair growth on any of the available nutrients, independent of sucrose metabolism itself. Alternatively, *C. albicans* lacks detectable extracellular invertase activity and hydrolyzes sucrose intracellularly via maltase.^48,49^ In *S. cerevisae*, engineering this maltase-dependent route slows sucrose consumption but increases respiration relative to the use of invertase.^50^ If *C. albicans* similarly relies more heavily on respiration during growth on sucrose, TCA cycle function may be especially costly to lose.

Although we cannot distinguish these two possibilities, the ambiguity in itself is reflective of the nutritional complexity of YPS and supports the system’s ability to capture condition-appropriate biological signals. Each condition also returned several uncharacterized gene hits. In one instance C3_05160C_A was depleted by up to four sgRNAs across all four conditions yet remains undescribed beyond a predicted rRNA-related role inferred from orthologs. Together, these screens return signal interpretable against known biology at a resolution set by the condition, while also nominating uncharacterized genes as candidate follow-up areas to explore new *C. albicans* biology.

Analysis of sgRNA performance across our screens helped define rules for CRISPRi sgRNA design in *C. albicans* governing both position and sequence. sgRNA position proved to be an important determinant of sgRNA activity. Our initial comparison of TSS versus start codon targeting in *KSP1* and *CRZ1* demonstrated repression from both reference points, with a modest advantage to TSS-proximal sgRNAs. This trend was not consistent genome-wide, as examining activity across all screens revealed sgRNAs were similarly effective at either reference point. Optimal repression occurred within a window of -50 to -150 bp upstream of the intended target, similar to the optimal targeting region described in *S. cerevisiae* (TSS to -125 bp).^29,51^ Seeing that both reference points were effective in our system was not unexpected, as repression both upstream and downstream of the TSS has been reported in other eukaryotic CRISPRi systems.^30,52^ Knowing that targeting either location can be used to design functional guides expands the number of sgRNAs that can be designed for a given gene and is advantageous for genes lacking TSS annotations. At the sequence level, the strong preference for a terminal guanine is consistent with established mammalian sgRNA design principles^53,54^, a feature already incorporated into the scoring metric of the sgRNA design tool used in this work.^33^ The limited influence of the composite efficiency score itself on sgRNA activity, also derived by this tool, likely reflects a fundamental mismatch between the tool’s intended application in Cas9-mediated cutting and its use in transcriptional repression by dCas9 here.

These findings provide practical guidance for sgRNA selection for future *C. albicans* strain construction and library design, within the sgRNA design space sampled here.

In all, this pooled CRISPRi library and the sgRNA design rules derived from it provide a foundation for broader functional genomic analysis in *C. albicans*. While we highlight several uncharacterized gene hits representing candidates for mechanistic follow-up, the condition-specific hit lists themselves are also a resource, linking hundreds of genes to measurable fitness contributions across four metabolic environments. More broadly, the design principles established here can inform construction of future CRISPRi strains and libraries to improve guide efficiency and reduce the number of sgRNAs required per gene, potentially aiding in achieving more complete library coverage. Because this library exists as a plasmid pool, the biological questions its screening can address need not be confined to SC5314. Transforming into other *C. albicans* isolates would distinguish fitness requirements shared across *C. albicans* from those specific to a strain. While we demonstrate the platform’s utility under defined *in vitro* conditions, its applications naturally extend to additional contexts such as antifungal stress or ultimately to more complex in vivo models. This offers a path toward understanding how *C. albicans* genetic requirements for fitness shift across environments and strain backgrounds and provides access to a considerable amount of biology that, for a genome still largely uncharacterized, remains out of reach.

### Limitations of the study

A limitation of this study is incomplete library coverage, occurring at three stages of library generation. Genes lacking a suitable PAM site were not included in the sgRNA library design stage and are therefore absent from the plasmid pool, representing 96% of ORFs.

Transformation into *C. albicans* reduced coverage further to 83%, with sgRNA number varying and a median of two per gene. Finally, sgRNAs falling below read-count thresholds were excluded from screen analysis during quality control to balance the signal-to-noise ratio. As such, our screens may report the presence of a fitness defect more reliably than its absence. That is, absence of a gene from a particular hit list may not necessarily translate to no phenotype, but instead the gene may lack sgRNAs altogether, be represented by ineffective sgRNAs or not pass the initial count threshold to be included in analysis. A second limitation is that repression is partial with CRISPRi and varies between sgRNAs meaning that phenotypes reflect reduced dosage rather than complete loss of function. As a result, genes whose sgRNAs confer weaker repression may be missed. The degree of repression for each gene is not uniform across the library, which limits comparisons of effect size between different genes.

## Methods

A full list of strains, plasmids, oligonucleotides and media recipes can be found in the supplementary material tables **S10, S11, S12, S13**, respectively.

### sgRNA design

To compare sgRNA target location and CRISPRi efficacy, we designed sgRNA sequences by first retrieving the flanking sequences for test genes in *C. albicans* SC5314 from the *Candida* genome database^9^ From these sequences we defined target regions upstream the predicted TSS^32^ or start codon, and inputted these sequences into the Eukaryotic Pathogen CRISPR guide RNA/DNA Design Tool to acquire all possible sgRNAs in each region per gene.^33^ We selected the top ranking sgRNA sequences spanning the distance of each region. For individual CRISPRi strains used in validation experiments, the sequence was obtained from the pooled sgRNA library (see sgRNA library design in methods). sgRNAs were ordered individually as single-stranded DNA oligonucleotides in both the forward and reverse complement orientation from IDT with overhangs corresponding to SapI restriction sites on the CRISPRi plasmid backbone: forward sgRNA sequence: 5’-**CGA**-N20-3’, reverse sgRNA sequence: 5’-**AAC**-N20-3’. Overhangs corresponding to SapI sites are bolded and ‘N20’ represents the sgRNA sequence. All oligonucleotides were reconstituted in Nuclease Free Duplex Buffer (IDT, cat. 11-05-01-12) and duplexed by heating at 94°C for 1 min, combining 1:1 with counterpart oligo and heating again at 94°C for 2 min.

### Golden Gate cloning

To clone the duplexed sgRNA oligos into the constitutive or inducible CRISPRi plasmid, a Golden Gate cloning strategy was used as previously described.^17,55^ Briefly, reactions were prepared using 1µL of 100µM duplexed sgRNA, 1000ng of CRISPRi plasmid, 2µL of 10x rCutSmart^TM^ buffer (NEB, cat. B6004S), 2µL of 10mM ATP (NEB, cat. P0756S), 1µL of 400,000 U/mL T4 DNA Ligase (NEB, cat. M0202S), 1µL of 10,000 U/mL SapI enzyme (NEB, cat. R0569S), and nuclease-free water to reach a final reaction volume of 20µL. Reactions were then incubated in a thermocycler with the following conditions: 37°C for 2 min, 16°C for 5 min, cycled 99x, 65°C for 15 min, 80°C for 15 min, and held at 4°C. After cycling is complete and before transformation, Golden Gate cloning products were treated with 1µL of SapI and incubated at 37°C for 1 hr followed by a 65°C heat inactivation step for 20 min in order to linearize any uncloned plasmid backbone.

### Bacterial transformation

A standard chemical transformation was performed by adding 1µL of Golden Gate cloning product to 50µL of chemically competent *Escherichia coli* DH5⍺ cells (NEB, cat. C2987H). The cell and plasmid mixture was incubated on ice for 30 min, followed by a 30 s heat shock step at 42°C and 5 min incubation on ice. For the outgrowth, 950µL of SOC medium (NEB, cat. B9020S) was added to the cells and incubated at 30°C for 1 hr before plating cells on LB agar containing NAT (250 µg/mL, Jena Bioscience, cat. AB-102L) and Ampicillin (100µg/mL, BioShop, cat. AMP201.5). Plates were incubated at 30°C for approximately 48 hr, and colonies were then PCR tested for presence of the integrated sgRNA N20 sequence into the plasmid backbone. The primer pair consisted of one of the ssDNA sequences containing the N20 sequence of interest, and a primer complimentary to the CRISPRi backbone upstream or downstream of the sgRNA cloning site (see **Table S12**). Overnight cultures of positive-testing colonies were prepared and plasmids were extracted from bacteria using the GeneJET plasmid miniprep kit (Thermo Scientific, cat. K0503).

### Fungal transformation

CRISPRi plasmids were integrated into the *NEUT5l* locus of *C. albicans* SC5314 using the chemical Li-Ac PEG yeast transformation protocol as described previously.^55,56^ Briefly, ∼6µg of CRISPRi plasmid was linearized overnight at 37°C using 1µL of 10,000 U/mL PacI enzyme (NEB, cat. R0457L), 1µL of 10,000 U/mL SapI, 5µL 10X rCutSmart and nuclease-water to a final volume of 50 uL. An overnight culture of *C. albicans* SC5314 was grown in YPD at 25°C shaking at 250 rpm, and ∼5×10^7^ cells were harvested for each transformation. Cells were then pelletted at 400*g* for 5 min, the supernatant was removed, and a transformation mastermix consisting was added consisting of: 800µL of 50% polyethylene glycol (PEG), 100µL of 1M lithium acetate (LiAc) (pH 7.4). 100µL of 10x Tris-EDTA (TE) buffer, 40µL of 10 mg/mL ssDNA (ThermoFisher, cat. 15632-011) and 20µL of 1M dithiothreitol. Linearized plasmid was then added to the cell and transformation mixture, and the cells were flicked to resuspend before incubating statically for 1 hr at 30°C. Following this, the cells were heat shocked at 42°C for 45 min in a water bath. The cells were washed twice with 1mL of YPD, then transferred to 5mL of YPD containing 250ng/mL of ATc (Alfa Aesar, cat. J66688) and grown for 4 hr at 30°C with shaking at 250rpm. After outgrowth, the transformations were then pelletted and plated onto YPD agar plates containing 250µg/mL NAT and 250ng/mL ATc. Plates were incubated at 30°C for ∼48 hours, and colonies were then PCR tested for integration into the *NEUT5L* locus in the same manner as in bacteria .

### RNA extraction and RT-qPCR

To compare repression conferred by sgRNAs at different target locations, we performed RNA extractions and RT-qPCR. Overnight *C. albicans* CRISPRi experimental strains and a non-targeting control strain were subcultured at a starting OD_600_ of 0.05 in 50 mL of YPD medium at 37°C and shaking at 250 rpm. Strains were subcultured until the OD_600_ reached between 0.2 and 0.5 where they were then pelletted and frozen at -80°C. RNA extractions were then performed using the RNeasy Mini Kit (Qiagen, cat. 74104). cDNA synthesis was performed using a High Capacity cDNA Reverse-Transcription kit (Applied BioSystems cat. 4368814).

Briefly, 20 µl reactions were prepared with 2µL of 10X reverse-transcription buffer, 0.8 µL of 25X dNTPs, 2µl of random primers, 1 µl of 50 IU/µL MultiScribe Reverse Transcriptase, 4.2 µL of nuclease-free water and 10 µL of RNA (1µg). Reverse-transcription reactions were run under the following conditions: 10 min at 25°C, 120 min at 37°C, 5 min at 85°C. Real-time PCR assays were conducted using a QuantStudio 7 Pro Real-Time PCR system from Thermo Fisher Scientific. Reaction mixtures containing 10 µL of 2X SsoAdvanced Universal Inhibitor-Tolerant SYBR supermix (Bio-Rad, cat: 172-5017), 0.8 µL of PCR forward and reverse primer mix (see **Table S12**) at 5 uM for a final concentration of 200 nM, 4.2 µL of nuclease-free water and 5 µL of diluted cDNA. Reactions were run under the following conditions: 98 C for 3 min, 40 cycles of a two-step qPCR (98°C for 10s and 60°C for 30°s). To quantify fold-repression, C_T_ values for the experimental gene were compared to the housekeeping gene *ACT1* to obtain a ΔC_T_ value for each strain. The ΔC_T_ values for each experimental strain was compared to the ΔC_T_ of the control strain to obtain ΔΔC_T_ and finally a fold difference in gene expression of the experimental gene. Data was plotted using GraphPad Prism (version 11).

### sgRNA library design

For sgRNA library design, we first retrieved flanking sequences from all ORFs (n=6193) on chromosomes 1 through R (A allele only) from *Candida* Genome Database using the Batch Download Tool.^9^ In our initial assessment of sgRNA positional effects, we found significant repression was achieved both near the TSS and start codon of two test genes, with stronger repression near the TSS. Incorporating this finding, while also aiming to maximize promoter coverage, accommodate variable TSS positions and sgRNA target site availability, we designed sgRNAs for different regions of the promoter based on TSS location for three scenarios: 1. For genes with a predicted TSS within 140 bp of the start codon, we selected the top six ranking sgRNA sequences located between 0 and -300 bp of the start codon; 2. For genes with a predicted TSS >140 bp from the start codon, we selected the top five ranking sgRNAs between -300 to +50 bp relative to the TSS and the top three ranking sgRNAs between 0 and -300 bp from the start codon; and 3. For genes with no predicted TSS data, we selected the top four ranking sgRNAs between 0 and -300 bp of the start codon, and the top three ranking sgRNAs between -300 and -600 bp of the start codon. This was rationalized on the basis that a significant portion of ORFs in the *C. albicans* genome had a weighted 5’ UTR length between 0-300 bp. Predicted dominant TSS’s for ORFs were obtained from YeasTSS.^32^ We isolated the appropriate region of each ORF flanking sequence for each of the three scenarios, using a script found on our Github: https://github.com/TheShapiroLab/Pooled-Library-Build.

Each isolated promoter region was then input into the Eukaryotic Pathogen CRISPR guide RNA/DNA Design Tool (batch mode) to output all possible sgRNA sequences per gene.^33^

All sequences filtered to remove any duplicate sgRNAs due to overlapping isolated promoter regions (design scenario 2), sequences that contained SapI or PacI restriction enzyme sites, included any non-ATCG nucleotides (e.g., ‘N’ nucleotides), duplicate sgRNAs from intergenic regions. Next, the corresponding number of sgRNAs from our design strategy were selected based on the tool’s predicted efficiency score metric (‘Total score’). The final N20 sequences were then flanked with primer binding sites for library amplification and SapI RE sites for subsequent cloning. We also designed 350 non-targeting sgRNAs (∼1% of the library), as previously done in other similar systems.^57^ Non-targeting sgRNA sequences were adapted from random controls in a previous CRISPRi screen in yeast^29^ which were used only if there were more than 5 mismatches to the *C. albicans* genome using the CGD BLASTn tool.^9^ The final sgRNA library consisted of 35,168 unique sgRNAs found in **Table S1**. The sgRNA library was purchased and synthesized from Twist Bioscience (South San Francisco, CA, USA) as a pool of single-stranded DNA oligonucleotides.

### Pooled plasmid library generation

To generate a pooled fungal library, a series of cloning, validation and transformation steps were followed, adapted from a previously described protocol to accommodate library size.^34^ First, the sgRNA oligo library was hydrated to 10 ng/µL in pH 8.0 TE buffer warmed to 55°C. The KAPA HiFi HotStart plus dNTPS (100U) kit (Roche, cat. 7958897001) was used. Briefly, 10 ng (1 uL) of the oligo pool was combined with 5µL of 5X KAPA HiFi Fidelity Buffer, 0.75 µL of 10mM dNTP, 0.5 µL KAPA DNA polymerase 0.75 µL of forward and reverse amplification primers (see **Table S12**). The reaction was incubated in a thermocycler with the following conditions: 1) 3 min at 95°C, 2) 20 s at 98°C, 3) 15 s at 69°C, 4) 15s at 72°C, 5) 1 min at 72°C, with steps 2-4 cycled 10 times. The PCR product was purified using the DNA Clean & Concentrator-5 kit (Zymo Research, cat. D4013). We then prepared Golden Gate Cloning reactions in triplicate as previously described (see Single strain Golden Gate cloning), using roughly 1800 ng of CRISPRi inducible plasmid vector and ∼30 ng of insert DNA.

To propagate the pooled plasmid library, the cloned golden gate product was transformed in eight replicates into 10-beta Electrocompetent *E. coli* (NEB, cat. C3020K). First, 40 µL of cells were thawed on ice for 10 minutes. To each transformation, 1.5 µL of DNA from each golden gate reaction was mixed (three transformations from golden gate 1 and 2 and two transformations from golden gate 3). The entire volume of cells from each transformation was transferred into an pre-chilled Electroporation Plus Cuvette (Fisherbrand, cat. FB102).

Electroporations were performed with a MicroPulser™ Electroporation Apparatus from BioRad with the ‘EC2’ preset (2500 V for 5.0 ms). Immediately after electroporation, 1 mL of soc outgrowth media was added to each cuvette and incubated at 30°C shaking at 240 rpm for 1 hour. After outgrowth, 5 µL of each transformation diluted in 45 µL of sterile water was plated on LB AMP(100µg/mL)+NAT (250µg/mL) agar and incubated at 30°C to estimate transformation efficiency. The rest of the cells were distributed across four 2L flasks each containing 500 mL of LB, 0.35% SeaPrep Agarose (Lonza, cat. 50302), AMP (100µg/mL) and NAT (250µg/mL).

Flasks were mixed and left to sit on ice for ∼1 hr to allow the agar to solidify before incubating at 30°C for ∼30 hours. After obtaining sizable colonies, all flasks were stirred to break apart agar, combined and pelletted at 4696 x*g*. Pellets were washed roughly three times in LB before resuspending in a total of 10 mL of liquid LB+AMP (100µg/mL) + NAT (250µg/mL). The library was combined 1:1 with 40% glycerol and stored at -80°C. The plasmid library was maxiprepped using a NucleoBond Xtra Maxi Plus EF kit (Macherey-Nagel, cat. 740424.1), as previously described^25,34^, to obtain high yields of plasmid library, suitable for fungal transformation and for validation through high-throughput sequencing.

### Pooled fungal library generation

To generate the pooled CRISPRi fungal library, our previously described *C. albicans* transformation method (see Fungal transformation in methods) was adapted and scaled. A total of 40 individual transformations were performed with the input DNA being digested plasmid library. All heat-shocked and washed cells were combined in a single 2 L flask containing 400 mL of YPD and 250ng/mL of ATc. After outgrowth, the flask was spun down at 4000 rpm for 4 mins and resuspended in 20 mL of YPD + 250ng/mL of ATc. To get an estimate of transformation efficiency, 100 µL of the resuspended cells were serially diluted and plated onto YPD + NAT (250µg/mL) + ATc (250ng/mL) agar. The remaining cell suspension was evenly distributed across four 3L fernbach flasks containing 300 mL YPD + NAT (250µg/mL) + ATc (250ng/mL)., solidified on ice for ∼1 hr and then incubated at 30°C for 2-3 days. After obtaining sizable colonies, all flasks were stirred to break apart agar, combined and pelletted at 4696 x*g*. Pellets were washed roughly three times in LB before resuspending in a total of 10 mL of liquid YPD + NAT (250µg/mL) + ATc (250ng/mL). The spun-down library was combined 1:1 with 40% glycerol and stored at -80°C. The final library was obtained by growing up a 1.8 mL cryostock of the spun-down library in a 2 L flask containing 500 mL of YPD + NAT (250µg/mL) + ATc (250ng/mL) for approximately 12 hours. The library outgrowth was archived at 1:1 with 40% glycerol at 40 OD/mL and stored at -80°C to be used for all subsequent competitive growth assays.

### Nutrient-rich medium (YPD) pooled library screening

To determine genes required for *C. albicans* fitness under standard laboratory conditions, we performed competitive growth assays in YPD at 37°C. First, the CRISPRi library was thawed on ice for 15 mins before inoculating six 500 mL flasks (three containing 100 mL of YPD+ATc (250ng/mL) and three containing only YPD) with 250 µL of the library. The cultures were incubated at 37 C and 250 rpm for ∼12 hours. Initial timepoint (T0) samples of 30 OD_600_ units were then frozen at -80 C. Next, each replicate flask was passaged into 50 mL in a 250 mL flask of its corresponding fresh media to an OD_600_ of 0.1. Flasks were incubated at 37°C with shaking at 250 rpm for 6-7 generations before being subcultured again, for a total of 3 times (∼18 generations). In the same manner as the T0 samples, final timepoint (T3) samples of 30 OD_600_ units were then frozen at -80°C. This assay was repeated in two separate experimental replicates.

### Multiple metabolic environment pooled library screening

To determine and compare genes required under distinct metabolic environments, we performed competitive growth assays, in a similar manner to those in YPD, in three more media types: YPS, SD+GlcNAc and SD+dextrose (see **Table S13** for media recipes). For the YPS screen, the initial timepoint samples were acquired in the same experiment of YPD experimental replicate 2 (see Nutrient-rich medium (YPD) competitive growth assay). All six replicates (3 with aTc and 3 without aTc) were then passaged into 50 mL of YPS (with and without aTc) in a 250 mL flask of its corresponding fresh media to an OD_600_ of 0.1. Flasks were incubated at 37°C shaking at 250 rpm for 6-7 generations before being subcultured again, for a total of 3 times (∼18 generations). In the same manner as the T0 samples, final timepoint (T3) samples of 30 OD_600_ units were then frozen at -80°C. For screens in SD+GlcNac and SD+dextrose the CRISPRi library was first thawed on ice for 15 mins before inoculating six 500 mL flasks (three containing 100 mL of SD+dextrose+ATc (250ng/mL) and three containing only SD+dextrose) with 250 µL of the library. The cultures were incubated at 37°C and 250 rpm for ∼12 hours.

Initial timepoint (T0) samples of 30 OD_600_ units were then frozen at -80°C. Next, each replicate flask was passaged into 50 mL in a 250 mL flask of either SD+dextrose (with and without aTc) or SD+GlcNAc (with and without aTc). All flasks were incubated at 37°C with shaking at 250 rpm for 6-7 generations before being subcultured again into the same corresponding medium, for a total of 3 times (∼18 generations). In the same manner as the T0 samples, final timepoint (T3) samples of 30 OD_600_ units were then frozen at -80°C.

### Genomic DNA extraction

To extract genomic DNA from all samples before high-throughput sequencing, we used a phenol chloroform genomic DNA isolation method. Briefly, frozen pellets of 30 OD_600_ units were thawed and spun down in a “tough” micro-centrifuge tube (Sigma, cat. EP022363344) before resuspension in 200 µL of a homemade lysis buffer (2% Triton X-100 (BioShop, cat. TRX777.500), 1% SDS, 100 mM NaCl, 10 mM Tris-Cl (pH 8.0), 1 mM Na2EDTA). To the resuspended cells, 200 µL of phenol:chloroform:isoamyl alcohol (25:24:1) and a scoop of acid washed glass beads (Sigma Aldrich, cat. G8772-100G), roughly the same size as the pellet, were added. Samples were then beaten in a bullet blender for 4 mins and pelletted at 13, 000x*g* for 5 mins. The top (aqueous) layer was then transferred into a new “tough” micro-centrifuge tube. Then, 200 µL of phenol:chloroform:isoamyl alcohol was added again and the mixture was beaten in a bullet blender for 1 min and pelletted at 13,000 x*g* for 5 mins. The top (aqueous) layer was transferred into a standard microcentrifuge tube before 1/10 volume of 3 M pH 5.2 sodium acetate and 2 volumes of chilled 95% ethanol were added. Each sample was incubated at -20°C for 15 mins and then centrifuged at 13, 000x*g* for 15 mins at 4°C. The supernatant was discarded. Next, the pellet was re-suspended in 400 µL of pH 8.0 TE buffer with 3 µL of 10 mg/mL RNase and incubated for 5 mins at 37°C. After incubation, 40 µL of 3 M pH 5.2 sodium acetate and 800 µL of prechilled 95% ethanol were added. Samples were then incubated at -20°C for 15 mins before centrifuging at 13,000 x*g* for 15 mins. The supernatant was discarded and pellets were left to dry for ∼10 mins. Finally, pelletted genomic DNA was re-suspended in nuclease-free water. DNA concentration of samples were quantified via NanoDrop.

### NGS library preparation and sequencing

Library preparation for high-throughput sequencing (NGS) was performed in two successive PCR reactions. First, the sgRNA barcode region from the CRISPRi plasmids was amplified using primers with appended homology to the illumina sequencing adaptors. To do this, quadruplicate reactions were set up containing 1000 ng of sample DNA (volume varies based on DNA concentration), 25 µL of NEBNEXT® High-Fidelity 2X PCR Master Mix (NEB, cat. M0541L), 2.5 µL of each primer (see **Table S12**) at 10 uM and nuclease-free water to a total volume of 50 uL. Reactions were incubated in a thermocycler with the following conditions: 1) 98°C for 30s, 2) 98°C for 10s 3) 61°C for 30 s and 4) 72°C for 30 s, 5) 72°C for 2 mins, with steps 2-4 cycled 25x. PCR products replicates were pooled together and cleaned up using the NucleoMag kit (Macherey-Nagel via D-MARK Biosciences, cat. 744970.5), as per manufacturers instructions using a 1.8:1 bead to DNA ratio. DNA concentrations were then quantified via NanoDrop. In the second PCR reaction, complete illumina index primers were appended to each sample. To do this, a single reaction was set up containing 500 ng of PCR 1 amplicon (volume varies based on DNA concentration), 25 µL of NEBNEXT® High-Fidelity 2X PCR Master Mix, 5 µL of an illumina index primer pair at 10 uM and nuclease-free water to a volume of 50 uL. Reactions were incubated in a thermocycler with the following conditions: 1) 98°C for 30s, 2) 98°C for 10s 3) 55°C for 30 s and 4) 72°C for 30 s, 5) 72°C for 2 mins, with steps 2-4 cycled 8x. PCR products replicates were cleaned up using the NucleoMag kit (Macherey-Nagel via D-MARK Biosciences, cat. 744970.5), as per manufacturers instructions using a 1:1 bead to DNA ratio.

In preparation for sequencing, all samples were pooled together to a concentration of 5 ng/uL, as determined by Qubit and sent for sequencing. Libraries were sequenced on either Illumina MiSeq (University of Guelph Advanced Analysis center, Guelph, CA) or Illumina NovaSeq X (SeqCenter, Pittsburgh PA).

### Competition assay data analysis

All data analysis and visualization was performed in Python 3 unless otherwise stated and based on previously described methods.^25,31^ First, forward and reverse raw sequencing reads were assembled, trimmed and aggregated using VSEARCH^58^ PEAR^59^. Processed reads were then counted by perfect match of a designed library sgRNA sequence and an 8-nucleotide anchor on each side. For inclusion in the plasmid library, we used a minimum read count threshold of 50. For inclusion in the fungal library, we compared across all 18 initial timepoint (T0) replicates of the screens. An sgRNA was considered present in a screen if it reached >50 counts in at least 3 of its 6 T0 replicates and retained in the final fungal library if it was present in at least 2 of the 3 screens. To describe abundance distribution, the median raw count across all 18 T0 samples was calculated for each designed sgRNA (**Figure S1**).

For pooled screening analysis, sgRNA counts were converted to frequencies by first adding a pseudocount of 1 to all counts before normalization. Next, we measured changes in relative abundance of each sgRNA as determined by log_2_-fold change, calculated by the difference in log_2_(frequency of sgRNA at final timepoint) and log_2_(frequency of sgRNA at initial timepoint. We used a minimal read count threshold of 200 reads at T0 to balance signal and noise and to filter out sgRNAs with poor coverage. To determine a log_2_FC threshold for significance, we fit a normal distribution to the log_2_FC values of the non-targeting sgRNAs. This gave the expected false positive rate at any log_2_FC value and we set the significance threshold as the log_2_FC value at which the estimated false discovery rate reached 5%. One non-targeting sgRNA (#294, 5’-AGTAAACGCGTGCATGGAGG-3’) was depleted across multiple screening conditions and as such was excluded from the control distribution and thresholding for all analyses. Significance thresholds were set independently in each screen, per condition. Gene Ontology (GO) enrichment analysis on gene hits was performed using *Candida* Genome database^9^, with identifiable T0 genes as the background set. To compare the magnitude of effect between screens, sgRNA log_2_FCs were converted to z-scores within each screen. Z-scores were calculated using the same fitted distribution for significance thresholding. Each sgRNA’s log_2_FC was expressed relative to the mean and standard deviation of the non-targeting sgRNAs in the same screen. Gene-level z-scores were calculated as the median of sgRNA z-scores for each gene.

### Growth curve assays

Overnight cultures of *C. albicans* strains were grown in YPD at 30°C overnight, shaking at 250 rpm. Strains were then diluted to an OD_600_ of 0.01 in YPD and 100µL of this dilution was then added into a 96-well plate containing 100µL of growth medium for a final volume of 200µL. Each strain was tested in biological duplicates, with each having three technical replicates. A Tecan Infinite 200 PRO microplate reader was used to record absorbance over a 24 hour growth period at 37°C with orbital shaking at 4-mm amplitude for 1000s. OD_600_ measurements were taken every 20 minutes.

## Acknowledgments

The authors thank members of the Shapiro lab for helpful discussions and feedback. MF and NCG are supported by NSERC CGS-D awards; AH is supported by an Ontario Graduate Scholarship (OGS); LFW was supported by an NSERC PGS-D award; PCD was supported by a Fonds de Recherche du Québec - Santé (FRQS) postdoctoral fellowship (https://doi.org/10.69777/376319); RSS is supported by an NSERC Canada Research Chair.

This work was supported by the CIHR Project Grant (PJT206047) and the NSERC Discovery Grant (RGPIN-2026-04298) awarded to RSS.

---

**Figure S1.**
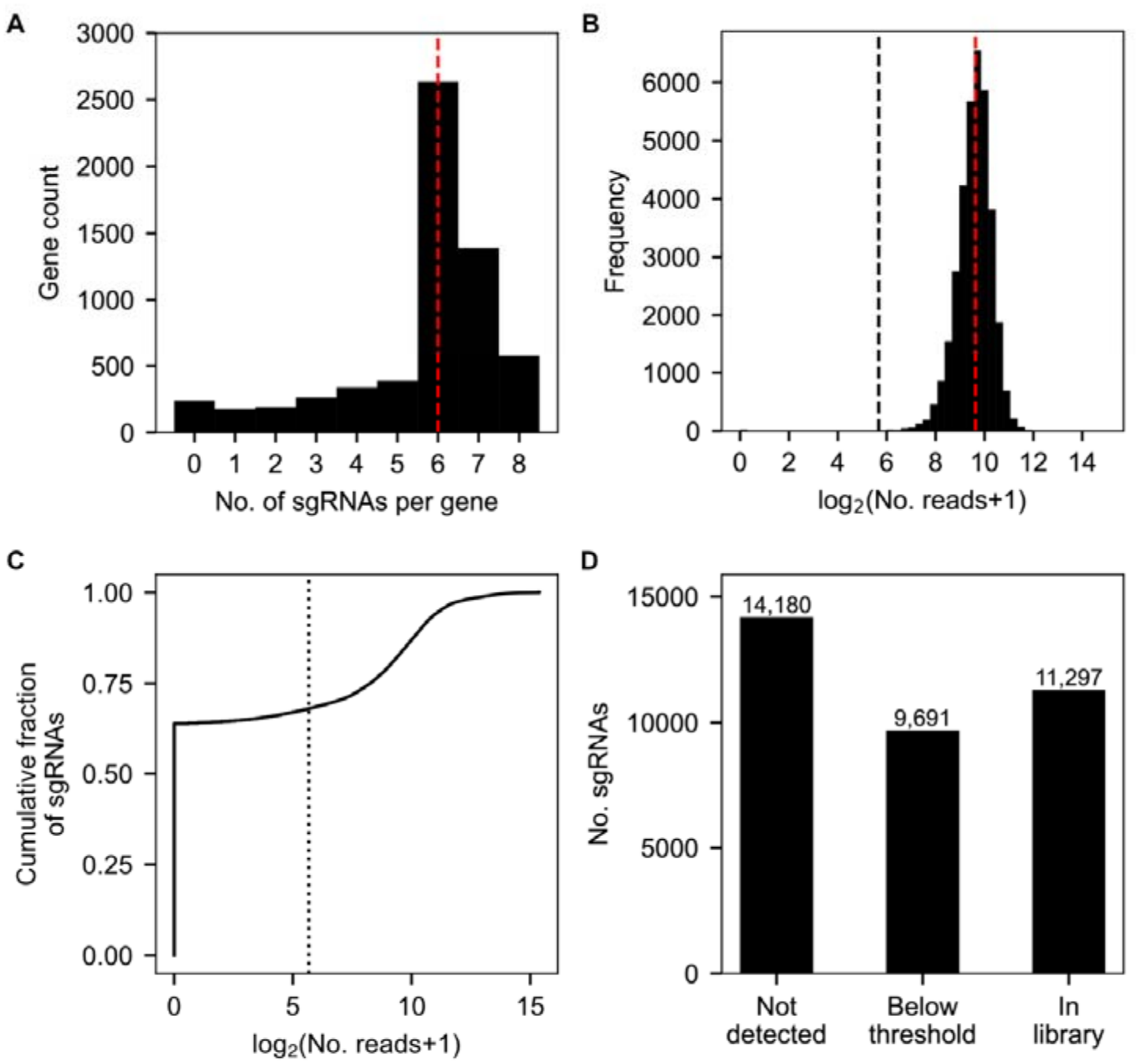
Library coverage in plasmid and fungal pools. **A.** Histogram depicting the number of sgRNAs per gene in the plasmid library. The median is denoted by the red dashed line. **B.** Histogram of sequencing read counts per sgRNA in the plasmid library, sequenced at ∼850X depth. The red dotted line denotes the median number of reads and the black dotted line denotes the minimal abundance threshold for inclusion (50 read counts). **C.** Cumulative distribution of sgRNA abundance in the fungal library. To obtain the distribution of sgRNAs in the fungal library, we used the median read count per sgRNA across 18 T0 samples (three screens x 6 replicates, ± ATC), for all 35,168 designed sgRNAs in the library. The black dotted line denotes the minimal abundance threshold for inclusion (50 read counts). sgRNAs were deemed reliably included in the final fungal library if they reached ≥ 50 counts in at least 3 of 6 T0 replicates in at least 2 of 3 screens (n=11, 297). **D.** Recovery of sgRNAs in the fungal library. Of 35,168 designed sgRNAs, 14,180 (40.3%) were not detected in any of the 18 T0 samples, 9,691 (27.6%) were detected but did not meet inclusion criterion and 11,297 (32.1%) were retained in the final library.

**Figure S2.**
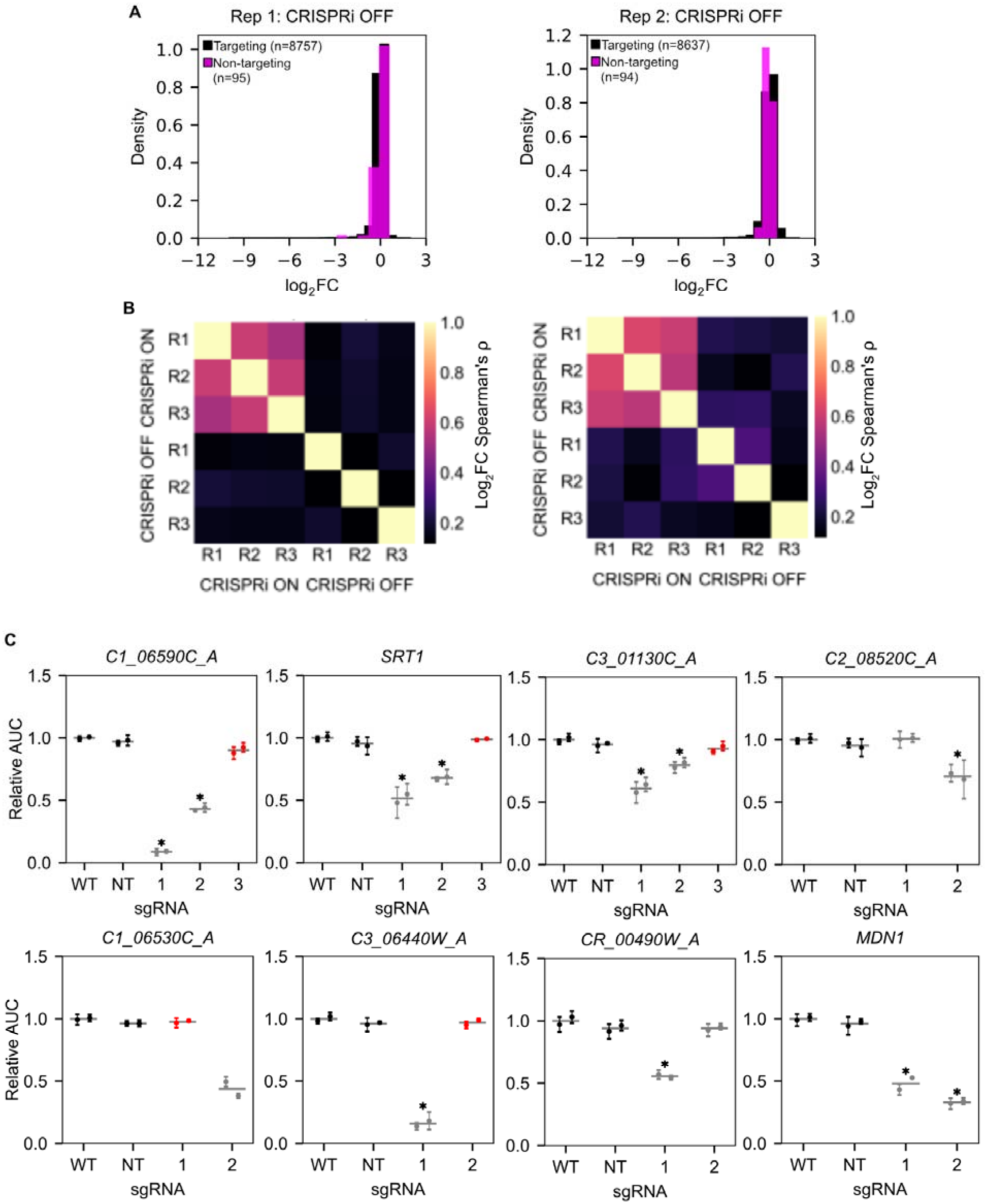
Rich medium (YPD) screen quality control and growth curve validation of hits. **A.** Distributions of sgRNA log_2_FCs with CRISPRi off, from the initial inoculum to the final timepoint after 18 generations of growth. **B.** Spearman’s rank correlation matrix across all nutrient-rich screen (YPD) samples in experimental replicates R1 (left) and R2 (right) (n=8276 to 9278 sgRNAs per comparison for R1 and n=7173 to 9093 for R2). **C.** Relative AUC from growth curve assays of CRISPRi strains expressing a non-targeting control sgRNA (NT) or sgRNAs targeting genes significantly depleted in the CRISPRi screens but not previously annotated as essential (*C1_06590C_A*, *SRT1*, *C3_01130C_A*, *C2_08520C_A*, *C1_06530C_A*), or genes significantly depleted in the CRISPRi screens and previously annotated as essential (*C3_06440W_A*, *C3_05160C_A*, *CR_00490W_A*, *MDN1*). AUC for each strain is normalized to WT (SC5314). Grey bars indicate the mean of two biological replicates and error bars show 95% confidence interval of 3 technical replicates. Control strains are depicted in black, screen-positive sgRNAs are depicted in grey and screen-negative sgRNAs are depicted in red. Asterisks mark sgRNAs that differ significantly from WT (two-sided Welch’s T-test vs WT, P<0.05).

**Figure S3.**
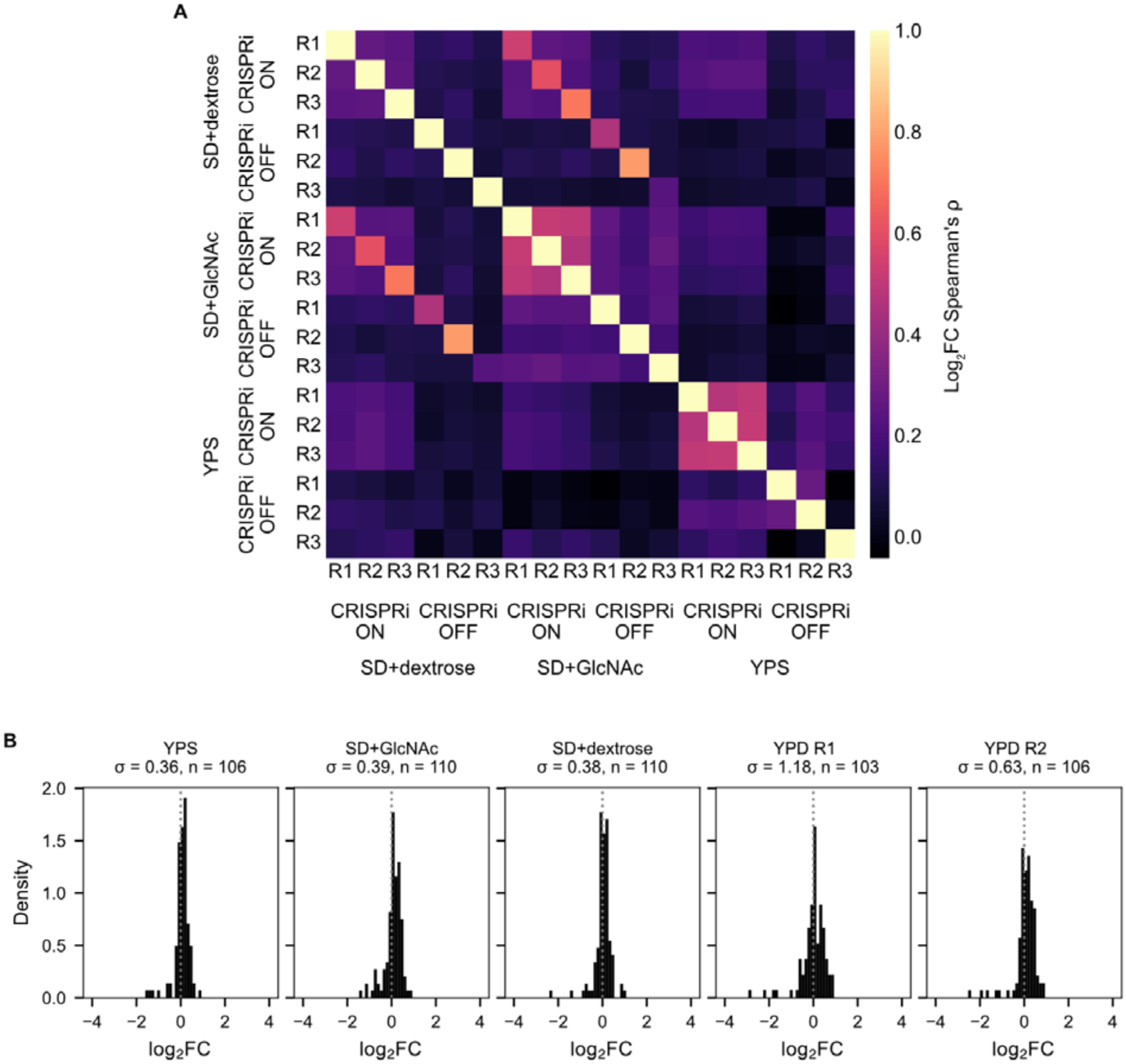
Quality control of CRISPRi screens across metabolic environments. **A.** Spearman’s rank correlation matrix across all samples from three metabolic environments: SD+dextrose, SD+GlcNAc and YPS (n=8288 to 10720 sgRNAs per comparison). **B.** Distribution of non-targeting sgRNA log_2_FCs, from the initial inoculum to the final timepoint after ∼18 generations of growth for each screened metabolic environment.

**Figure S4.**
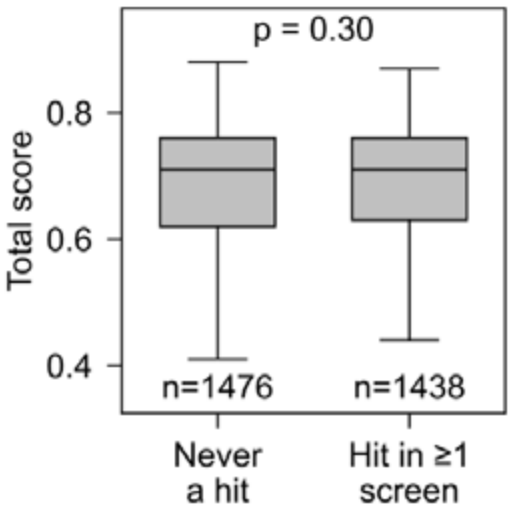
Predicted sgRNA efficiency does not distinguish hit from non-hit sgRNAs. Range of total scores for sgRNAs that were hits in at least one screen and sgRNAs that were never hits. All sgRNAs of genes with at least one hit sgRNA in any screen are included, with each sgRNA counted only once. Boxes show the median (centre line; 0.71 in both groups) and interquartile range and whiskers extend to 1.5 x IQR. Outliers are not shown. Groups were compared using a Mann-Whitney U test.

## Notes

### Competing Interest Statement

The authors have declared no competing interest.

## References

1. Denning, D.W. (2024). Global incidence and mortality of severe fungal disease. Lancet Infect. Dis. 24, e428–e438.

2. Kainz, K., Bauer, M.A., Madeo, F., and Carmona-Gutierrez, D. (2020). Fungal infections in humans: the silent crisis. Microb. Cell 7, 143–145.

3. Brown, G.D., Denning, D.W., Gow, N.A.R., Levitz, S.M., Netea, M.G., and White, T.C. (2012). Hidden killers: human fungal infections. Sci. Transl. Med. 4, 165rv13.

4. Köhler, J.R., Casadevall, A., and Perfect, J. (2014). The spectrum of fungi that infects humans. Cold Spring Harb. Perspect. Med. 5, a019273.

5. Pappas, P.G., Lionakis, M.S., Arendrup, M.C., Ostrosky-Zeichner, L., and Kullberg, B.J. (2018). Invasive candidiasis. Nat Rev Dis Primers 4, 18026.

6. Nash, A.K., Auchtung, T.A., Wong, M.C., Smith, D.P., Gesell, J.R., Ross, M.C., Stewart, C.J., Metcalf, G.A., Muzny, D.M., Gibbs, R.A., et al. (2017). The gut mycobiome of the Human Microbiome Project healthy cohort. Microbiome 5, 153.

7. Delavy, M., Sertour, N., Patin, E., Le Chatelier, E., Cole, N., Dubois, F., Xie, Z., Saint-André, V., Manichanh, C., Walker, A.W., et al. (2023). Unveiling Candida albicans intestinal carriage in healthy volunteers: the role of micro- and mycobiota, diet, host genetics and immune response. Gut Microbes 15, 2287618.

8. Lass-Flörl, C., Kanj, S.S., Govender, N.P., Thompson, G.R., 3rd, Ostrosky-Zeichner, L., and Govrins, M.A. (2024). Invasive candidiasis. Nat. Rev. Dis. Primers 10, 20.

9. Lew-Smith, J., Binkley, J., and Sherlock, G. (2025). The Candida Genome Database: annotation and visualization updates. Genetics 229. 10.1093/genetics/iyaf001.

10. Uthayakumar, D., Sharma, J., Wensing, L., and Shapiro, R.S. (2021). CRISPR-Based Genetic Manipulation of Candida Species: Historical Perspectives and Current Approaches. Frontiers in Genome Editing 2. 10.3389/fgeed.2020.606281.

11. Segal, E.S., Gritsenko, V., Levitan, A., Yadav, B., Dror, N., Steenwyk, J.L., Silberberg, Y., Mielich, K., Rokas, A., Gow, N.A.R., et al. (2018). Gene essentiality analyzed by *in vivo* transposon Mutagenesis and machine learning in a stable haploid isolate of *Candida albicans*. MBio 9. 10.1128/mbio.02048-18.

12. Oh, J., Fung, E., Schlecht, U., Davis, R.W., Giaever, G., St Onge, R.P., Deutschbauer, A., and Nislow, C. (2010). Gene annotation and drug target discovery in Candida albicans with a tagged transposon mutant collection. PLoS Pathog. 6, e1001140.

13. Noble, S.M., French, S., Kohn, L.A., Chen, V., and Johnson, A.D. (2010). Systematic screens of a Candida albicans homozygous deletion library decouple morphogenetic switching and pathogenicity. Nat. Genet. 42, 590–598.

14. Roemer, T., Jiang, B., Davison, J., Ketela, T., Veillette, K., Breton, A., Tandia, F., Linteau, A., Sillaots, S., Marta, C., et al. (2003). Large-scale essential gene identification in Candida albicans and applications to antifungal drug discovery. Mol. Microbiol. 50, 167–181.

15. Homann, O.R., Dea, J., Noble, S.M., and Johnson, A.D. (2009). A phenotypic profile of the Candida albicans regulatory network. PLoS Genet. 5, e1000783.

16. Shapiro, R.S., Chavez, A., Porter, C.B.M., Hamblin, M., Kaas, C.S., DiCarlo, J.E., Zeng, G., Xu, X., Revtovich, A.V., Kirienko, N.V., et al. (2018). A CRISPR-Cas9-based gene drive platform for genetic interaction analysis in Candida albicans. Nat Microbiol 3, 73–82.

17. Wensing, L., Sharma, J., Uthayakumar, D., Proteau, Y., Chavez, A., and Shapiro, R.S. (2019). A CRISPR Interference Platform for Efficient Genetic Repression in Candida albicans. mSphere 4. 10.1128/mSphere.00002-19.

18. Gervais, N.C., La Bella, A.A., Wensing, L.F., Sharma, J., Acquaviva, V., Best, M., Cadena López, R.O., Fogal, M., Uthayakumar, D., Chavez, A., et al. (2022). Development and applications of a CRISPR activation system for facile genetic overexpression in Candida albicans. G3. 10.1093/g3journal/jkac301.

19. Min, K., Ichikawa, Y., Woolford, C.A., and Mitchell, A.P. (2016). Candida albicans gene deletion with a transient CRISPR-Cas9 system. mSphere 1. 10.1128/mSphere.00130-16.

20. Román, E., Coman, I., Prieto, D., Alonso-Monge, R., and Pla, J. (2019). Implementation of a CRISPR-Based System for Gene Regulation in Candida albicans. mSphere 4. 10.1128/mSphere.00001-19.

21. Gervais, N.C., Rogers, R.K.J., Robin, M.R., and Shapiro, R.S. (2025). HyperdCas12a-based multiplexed genetic regulation in Candida albicans. Nucleic Acids Res. 53. 10.1093/nar/gkaf1402.

22. Huang, M.Y., and Mitchell, A.P. (2017). Marker Recycling in Candida albicans through CRISPR-Cas9-Induced Marker Excision. mSphere 2. 10.1128/mSphere.00050-17.

23. Vyas, V.K., Guy Bushkin, G., Bernstein, D.A., Getz, M.A., Sewastianik, M., Inmaculada Barrasa, M., Bartel, D.P., and Fink, G.R. (2018). New CRISPR Mutagenesis Strategies Reveal Variation in Repair Mechanisms among Fungi. mSphere 3, e00154–18.

24. Nguyen, N., Quail, M.M.F., and Hernday, A.D. (2017). An Efficient, Rapid, and Recyclable System for CRISPR-Mediated Genome Editing in Candida albicans. mSphere 2. 10.1128/mSphereDirect.00149-17.

25. Wensing, L.F., Després, P.C., Francis, D., Fogal, M., Hendriks, A., Gervais, N.C., Fikry, C., Adamu Bukari, A.-R., Gerstein, A.C., Cuomo, C.A., et al. (2026). Pooled CRISPRi screening reveals fungal-specific drug target candidates. Nat. Microbiol. 10.1038/s41564-026-02356-w.

26. Larson, M.H., Gilbert, L.A., Wang, X., Lim, W.A., Weissman, J.S., and Qi, L.S. (2013). CRISPR interference (CRISPRi) for sequence-specific control of gene expression. Nat. Protoc. 8, 2180–2196.

27. Bock, C., Datlinger, P., Chardon, F., Coelho, M.A., Dong, M.B., Lawson, K.A., Lu, T., Maroc, L., Norman, T.M., Song, B., et al. (2022). High-content CRISPR screening. Nature Reviews Methods Primers 2, 1–1.

28. Wang, T., Guan, C., Guo, J., Liu, B., Wu, Y., Xie, Z., Zhang, C., and Xing, X.-H. (2018). Pooled CRISPR interference screening enables genome-scale functional genomics study in bacteria with superior performance. Nat. Commun. 9, 2475.

29. Momen-Roknabadi, A., Oikonomou, P., Zegans, M., and Tavazoie, S. (2020). An inducible CRISPR interference library for genetic interrogation of Saccharomyces cerevisiae biology. Commun Biol 3, 723.

30. Gilbert, L.A., Horlbeck, M.A., Adamson, B., Villalta, J.E., Chen, Y., Whitehead, E.H., Guimaraes, C., Panning, B., Ploegh, H.L., Bassik, M.C., et al. (2014). Genome-Scale CRISPR-Mediated Control of Gene Repression and Activation. Cell 159, 647–661.

31. Gervais, N.C., Wensing, L.F., Chhina, M., Fogal, M., Després, P.C., Hoyer, L.L., Gerstein, A.C., and Shapiro, R.S. (2026). Chromosome-scale CRISPR screening reveals secretory pathway genes as drivers of aneuploidy-mediated antifungal tolerance. Preprint at bioRxiv, 10.64898/2026.07.23.740334 https://doi.org/10.64898/2026.07.23.740334.

32. McMillan, J., Lu, Z., Rodriguez, J.S., Ahn, T.-H., and Lin, Z. (2019). YeasTSS: an integrative web database of yeast transcription start sites. Database (Oxford) 2019, baz048.

33. Peng, D., and Tarleton, R. (2015). EuPaGDT: a web tool tailored to design CRISPR guide RNAs for eukaryotic pathogens. Microb Genom 1, e000033.

34. Wensing, L., Gervais, N., Després, P., Fogal, M., Hendriks, A., and Shapiro, R. (2026). Pooled CRISPRi and CRISPRa strain library build for Candida albicans. protocols.io, 10.17504/protocols.io.6qpvrb16plmk/v1

35. Lorenz, M.C., Pan, X., Harashima, T., Cardenas, M.E., Xue, Y., Hirsch, J.P., and Heitman, J. (2000). The G protein-coupled receptor gpr1 is a nutrient sensor that regulates pseudohyphal differentiation in Saccharomyces cerevisiae. Genetics 154, 609–622.

36. Fu, C., Zhang, X., Veri, A.O., Iyer, K.R., Lash, E., Xue, A., Yan, H., Revie, N.M., Wong, C., Lin, Z.-Y., et al. (2021). Leveraging machine learning essentiality predictions and chemogenomic interactions to identify antifungal targets. Nat. Commun. 12, 6497.

37. Fu, C., Xiong, E.H., Kupczok, L., Archambault, L.S., Wang, T.R.W., Holleran, C., Carruthers-Lay, D., Zhuang, T.X., Marcoccia, S., Zhang, H., et al. (2025). Expansion of the functional genomics GRACE library reveals genes relevant for temperature-dependent fitness in Candida albicans. PLoS Biol. 23, e3003409.

38. Noble, S.M., and Johnson, A.D. (2005). Strains and strategies for large-scale gene deletion studies of the diploid human fungal pathogen Candida albicans. Eukaryot. Cell 4, 298–309.

39. Hirakawa, M.P., Martinez, D.A., Sakthikumar, S., Anderson, M.Z., Berlin, A., Gujja, S., Zeng, Q., Zisson, E., Wang, J.M., Greenberg, J.M., et al. (2015). Genetic and phenotypic intra-species variation in Candida albicans. Genome Res. 25, 413–425.

40. Ropars, J., Maufrais, C., Diogo, D., Marcet-Houben, M., Perin, A., Sertour, N., Mosca, K., Permal, E., Laval, G., Bouchier, C., et al. (2018). Gene flow contributes to diversification of the major fungal pathogen Candida albicans. Nat. Commun. 9, 2253.

41. Gerstein, A.C., and Berman, J. (2020). Candida albicans genetic background influences mean and heterogeneity of drug responses and genome stability during evolution in fluconazole. mSphere 5. 10.1128/mSphere.00480-20.

42. Iracane, E., Arias-Sardá, C., Maufrais, C., Ene, I.V., d’Enfert, C., and Buscaino, A. (2024). Identification of an active RNAi pathway in Candida albicans. Proc. Natl. Acad. Sci. U. S. A. 121, e2315926121.

43. Du, H., Ennis, C.L., Hernday, A.D., Nobile, C.J., and Huang, G. (2020). N-Acetylglucosamine (GlcNAc) Sensing, Utilization, and Functions in Candida albicans. J. Fungi (Basel) 6, E129.

44. Jin, X., Luan, X., Xie, F., Chang, W., and Lou, H. (2023). Erg6 acts as a downstream effector of the transcription factor Flo8 to regulate biofilm formation in Candida albicans. Microbiol. Spectr. 11, e0039323.

45. O’Meara, T.R., Veri, A.O., Ketela, T., Jiang, B., Roemer, T., and Cowen, L.E. (2015). Global analysis of fungal morphology exposes mechanisms of host cell escape. Nat. Commun. 6, 6741.

46. Tao, L., Zhang, Y., Fan, S., Nobile, C.J., Guan, G., and Huang, G. (2017). Integration of the tricarboxylic acid (TCA) cycle with cAMP signaling and Sfl2 pathways in the regulation of CO2 sensing and hyphal development in Candida albicans. PLoS Genet. 13, e1006949.

47. Askew, C., Sellam, A., Epp, E., Hogues, H., Mullick, A., Nantel, A., and Whiteway, M. (2009). Transcriptional regulation of carbohydrate metabolism in the human pathogen Candida albicans. PLoS Pathog. 5, e1000612.

48. Williamson, P.R., Huber, M.A., and Bennett, J.E. (1993). Role of maltase in the utilization of sucrose by Candida albicans. Biochemical Journal 291, 765.

49. Geber, A., Williamson, P.R., Rex, J.H., Sweeney, E.C., and Bennett, J.E. (1992). Cloning and characterization of a Candida albicans maltase gene involved in sucrose utilization. J. Bacteriol. 174, 6992–6996.

50. Badotti, F., Dário, M.G., Alves, S.L., Jr, Cordioli, M.L.A., Miletti, L.C., de Araujo, P.S., and Stambuk, B.U. (2008). Switching the mode of sucrose utilization by Saccharomyces cerevisiae. Microb. Cell Fact. 7, 4.

51. Smith, J.D., Suresh, S., Schlecht, U., Wu, M., Wagih, O., Peltz, G., Davis, R.W., Steinmetz, L.M., Parts, L., and St Onge, R.P. (2016). Quantitative CRISPR interference screens in yeast identify chemical-genetic interactions and new rules for guide RNA design. Genome Biol. 17, 45.

52. Ishikawa, K., Soejima, S., Masuda, F., and Saitoh, S. (2021). Implementation of dCas9-mediated CRISPRi in the fission yeast Schizosaccharomyces pombe. G3 11. 10.1093/g3journal/jkab051.

53. Doench, J.G., Fusi, N., Sullender, M., Hegde, M., Vaimberg, E.W., Donovan, K.F., Smith, I., Tothova, Z., Wilen, C., Orchard, R., et al. (2016). Optimized sgRNA design to maximize activity and minimize off-target effects of CRISPR-Cas9. Nat. Biotechnol. 34, 184–191.

54. Doench, J.G., Hartenian, E., Graham, D.B., Tothova, Z., Hegde, M., Smith, I., Sullender, M., Ebert, B.L., Xavier, R.J., and Root, D.E. (2014). Rational design of highly active sgRNAs for CRISPR-Cas9-mediated gene inactivation. Nat. Biotechnol. 32, 1262–1267.

55. Wensing, L., and Shapiro, R.S. (2022). Design and generation of a CRISPR interference system for genetic repression and essential gene analysis in the fungal pathogen Candida albicans. Methods Mol. Biol. 2377, 69–88.

56. Halder, V., Porter, C.B.M., Chavez, A., and Shapiro, R.S. (2019). Design, execution, and analysis of CRISPR-Cas9-based deletions and genetic interaction networks in the fungal pathogen Candida albicans. Nat. Protoc. 14, 955–975.

57. Horlbeck, M.A., Gilbert, L.A., Villalta, J.E., Adamson, B., Pak, R.A., Chen, Y., Fields, A.P., Park, C.Y., Corn, J.E., Kampmann, M., et al. (2016). Compact and highly active next-generation libraries for CRISPR-mediated gene repression and activation. Elife 5, e19760.

58. Rognes, T., Flouri, T., Nichols, B., Quince, C., and Mahé, F. (2016). VSEARCH: a versatile open source tool for metagenomics. PeerJ 4, e2584.

59. Zhang, J., Kobert, K., Flouri, T., and Stamatakis, A. (2014). PEAR: a fast and accurate Illumina Paired-End reAd mergeR. Bioinformatics 30, 614–620.

