## Supplemental Figures for "Systematic CRISPRi profiling of the *Candida albicans* genome across metabolic environments"

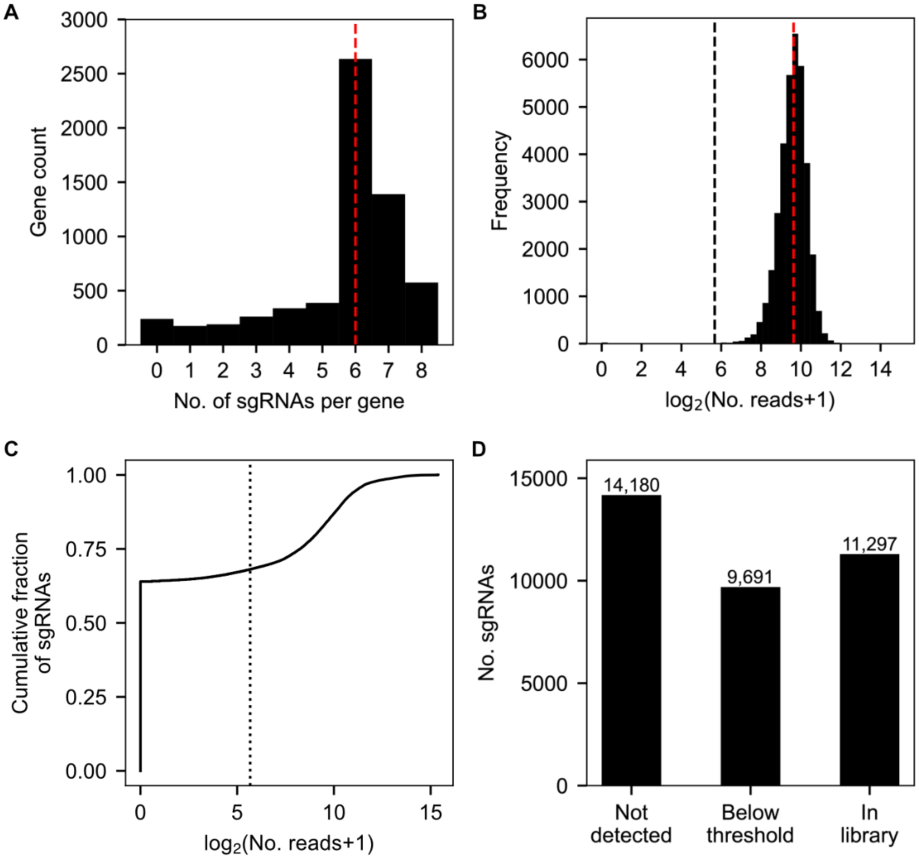


**Figure S1. Library coverage in plasmid and fungal pools. A.** Histogram depicting the number of sgRNAs per gene in the plasmid library. The median is denoted by the red dashed line. **B.** Histogram of sequencing read counts per sgRNA in the plasmid library, sequenced at ~850X depth. The red dotted line denotes the median number of reads and the black dotted line denotes the minimal abundance threshold for inclusion (50 read counts). **C.** Cumulative distribution of sgRNA abundance in the fungal library. To obtain the distribution of sgRNAs in the fungal library, we used the median read count per sgRNA across 18 T0 samples (three screens x 6 replicates, ± ATC), for all 35,168 designed sgRNAs in the library. The black dotted line denotes the minimal abundance threshold for inclusion (50 read counts). sgRNAs were deemed reliably included in the final fungal library if they reached ≥ 50 counts in at least 3 of 6 T0 replicates in at least 2 of 3 screens (n=11, 297). **D.** Recovery of sgRNAs in the fungal library. Of 35,168 designed sgRNAs, 14,180 (40.3%) were not detected in any of the 18 T0 samples, 9,691 (27.6%) were detected but did not meet inclusion criterion and 11,297 (32.1%) were retained in the final library.

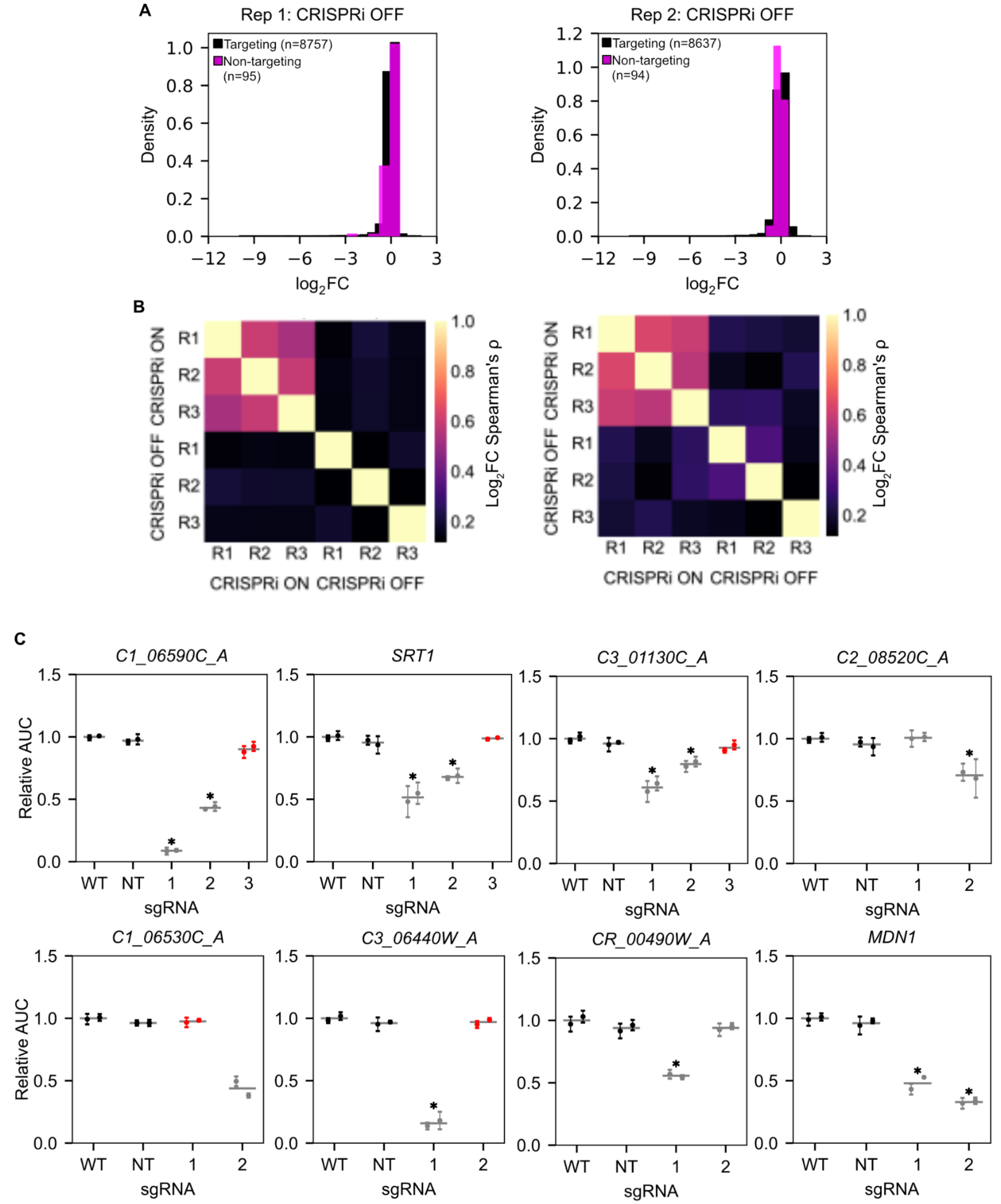


**Figure S2. Rich medium (YPD) screen quality control and growth curve validation of hits.** **A.** Distributions of sgRNA $log_2$FCs with CRISPRi off, from the initial inoculum to the final timepoint after 18 generations of growth. **B.** Spearman’s rank correlation matrix across all nutrient-rich screen (YPD) samples in experimental replicates R1 (left) and R2 (right) (n=8276 to 9278 sgRNAs per comparison for R1 and n=7173 to 9093 for R2). **C.** Relative AUC from growth curve assays of CRISPRi strains expressing a non-targeting control sgRNA (NT) or sgRNAs targeting genes significantly depleted in the CRISPRi screens but not previously annotated as essential (*C1_06590C_A*, *SRT1*, *C3_01130C_A*, *C2_08520C_A*, *C1_06530C_A*), or genes significantly depleted in the CRISPRi screens and previously annotated as essential (*C3_06440W_A*, *C3_05160C_A*, *CR_00490W_A*, *MDN1*). AUC for each strain is normalized to WT (SC5314). Grey bars indicate the mean of two biological replicates and error bars show 95% confidence interval of 3 technical replicates. Control strains are depicted in black, screen-positive sgRNAs are depicted in grey and screen-negative sgRNAs are depicted in red. Asterisks mark sgRNAs that differ significantly from WT (two-sided Welch’s T-test vs WT, $P<0.05$).

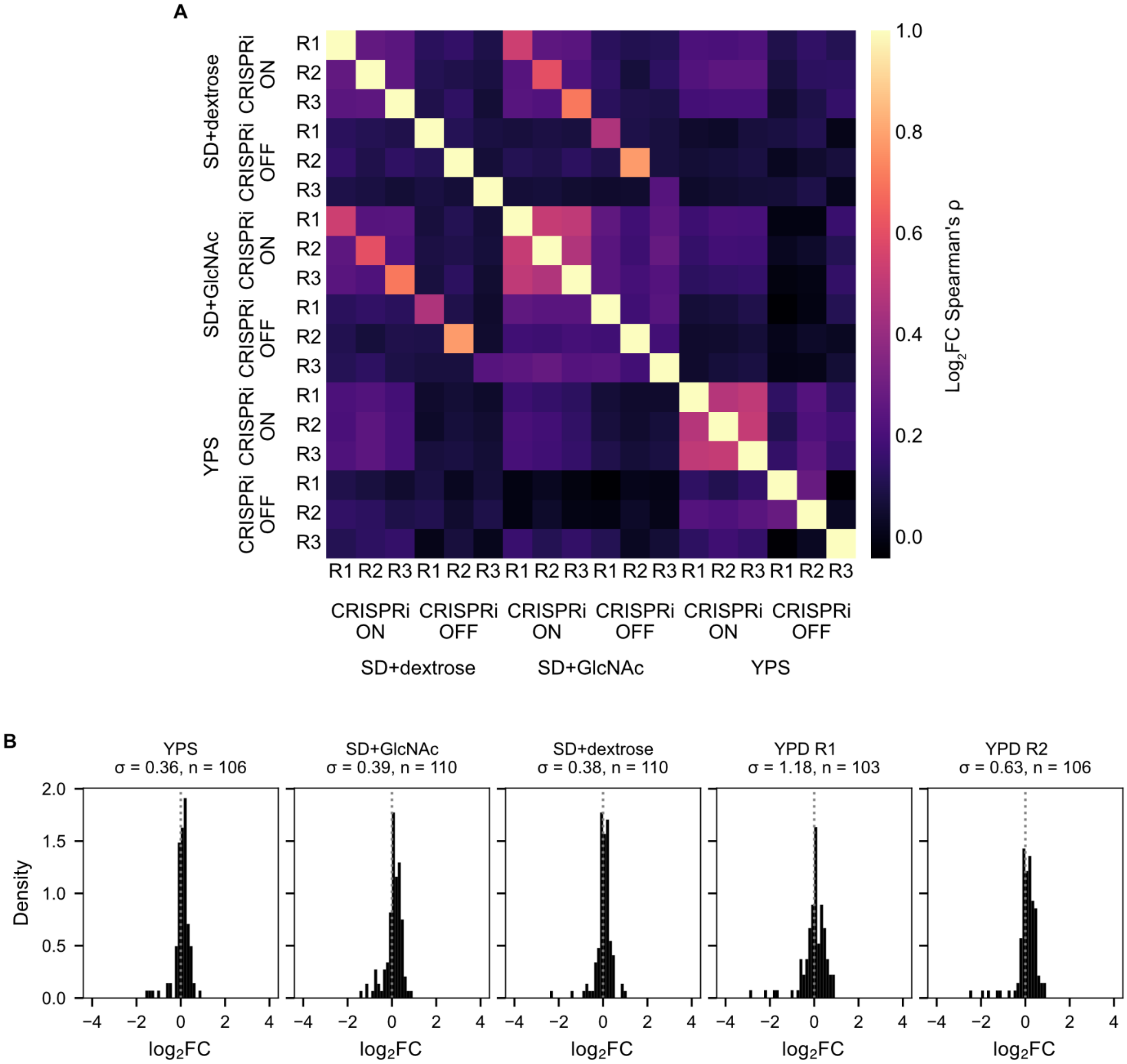


**Figure S3. Quality control of CRISPRi screens across metabolic environments. A.** Spearman’s rank correlation matrix across all samples from three metabolic environments: SD+dextrose, SD+GlcNAc and YPS (n=8288 to 10720 sgRNAs per comparison). **B.** Distribution of non-targeting sgRNA $log_2FCs$, from the initial inoculum to the final timepoint after ~18 generations of growth for each screened metabolic environment.

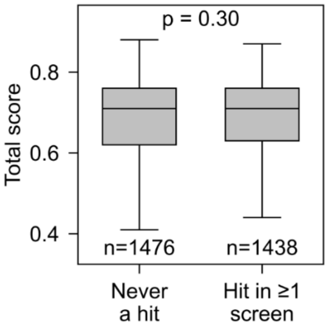


**Figure SX. Predicted sgRNA efficiency does not distinguish hit from non-hit sgRNAs.** Range of total scores for sgRNAs that were hits in at least one screen and sgRNAs that were never hits. All sgRNAs of genes with at least one hit sgRNA in any screen are included, with each sgRNA counted only once. Boxes show the median (centre line; 0.71 in both groups) and interquartile range and whiskers extend to 1.5 x IQR. Outliers are not shown. Groups were compared using a Mann-Whitney U test.
